# Targeted direct RNA sequencing reveals transcriptional and post-transcriptional remodeling of HIV-1 RNAs during infection

**DOI:** 10.64898/2026.12.24.776151

**Authors:** Ulyana Myerkina, Redmond P Smyth, Anne-Sophie Gribling-Burrer

## Abstract

The functional diversity of human immunodeficiency virus type 1 (HIV-1) RNAs arises from extensive alternative splicing and post-transcriptional regulation, yet their low abundance in infected cells limits their comprehensive characterization by nanopore direct RNA sequencing. Here, we developed a targeted RNA capture approach that increases HIV-1 sequencing depth approximately 15-fold without detectable bias in relative transcript isoform abundance, N6-methyladenosine (m⁶A) detection or polyA tail length estimates. Enhanced coverage confirmed preferential m⁶A deposition near the viral 3′ end, with no detectable methylation in the 5′ untranslated region, and revealed extensive premature polyadenylation at the 5′ long terminal repeat in plasmid-transfected cells compared with infected cells. Furthermore, the increased recovery of rare HIV-1-host chimeric RNAs provided complementary information on the genomic distribution and transcriptional consequences of proviral integration. Comparing 16 and 24 hours post-infection uncovered coordinated viral RNA remodeling during the transition to productive infection: chimeric transcription shifted from host-to-HIV to viral-to-host predominance, viral m⁶A levels declined across all major splicing classes despite stable global host methylation, and polyA tails shortened markedly on unspliced and partially spliced RNAs. Notably, virion-associated unspliced RNAs exhibited even shorter polyA tails than their cytoplasmic counterparts, raising the possibility that tail length is associated with viral RNA fate. Together, our approach expands the analytical scope of dRNA-seq and reveals the remodeling of the HIV-1 transcriptome and epitranscriptome during the transition to productive infection.

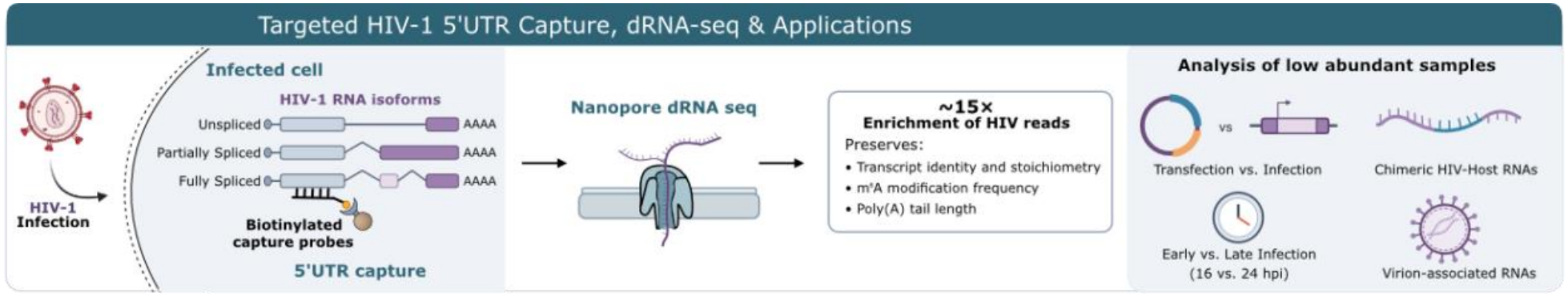

## Introduction

The expression of the human immunodeficiency virus type 1 (HIV-1) genome relies on a complex interplay between RNA processing, nuclear export and translation(1, 2). Alternative splicing generates more than 50 annotated RNA isoforms, grouped into three major classes: the 9-kb unspliced (US), 4-kb partially spliced (PS) and 2-kb fully spliced (FS) RNAs(3). The US transcript serves both as the mRNA encoding Gag and Gag-Pol and as the genomic RNA incorporated into progeny virions, whereas PS and FS transcripts encode the remaining viral proteins(2, 4). The production of these RNA species is temporally regulated, with early expression of FS transcripts encoding Tat, Rev and Nef followed by Rev-mediated nuclear export of US and PS RNAs. Long-read sequencing studies have further revealed the complexity and temporal dynamics of HIV-1 alternative splicing(3, 5).

The functional specialization of HIV-1 transcripts extends beyond their alternative exon composition. The viral 5′ untranslated region (5′ UTR) contains conserved structural elements involved in transcription(6), reverse transcription(7), RNA dimerization(8) and genome packaging(9–11). We previously demonstrated that, despite sharing the same 5′ UTR sequence, unspliced and spliced HIV-1 transcripts adopt distinct conformations that contribute to selective genome packaging(12, 13). These findings highlight the influence of the broader RNA context on the regulatory properties of shared sequence elements, raising the question of whether epitranscriptomic features exhibit similar transcript-specific patterns.

Among the modifications identified in HIV-1 RNA, N6-methyladenosine (m⁶A) has attracted considerable interest owing to its role in RNA metabolism(14–16). In mammalian cells, m⁶A is deposited primarily by the METTL3-METTL14 methyltransferase complex(17) at DRACH consensus motifs(18), removed by the demethylases FTO(19) and ALKBH5(20), and recognized by YTH-domain-containing reader proteins(21, 22). In HIV-1, m⁶A has been associated with both positive and negative effects on viral replication, including the regulation of nuclear export, gene expression and reverse transcription (23–26). Subsequent studies have also implicated m⁶A in viral RNA splicing, stability and the modulation of innate immune responses(27, 28).

The precise distribution of m⁶A along HIV-1 transcripts remains debated, particularly within the 5′ UTR. Antibody-based mapping studies reported divergent methylation profiles across the viral genome, with limited resolution and an inability to distinguish between splice isoforms(24–26). Nevertheless, functional studies implicated the methylation of two conserved adenosines within the 5′ UTR, in regulating the balance between viral RNA translation and packaging(29). The advent of nanopore direct RNA sequencing (dRNA-seq) has enabled site-specific and isoform-resolved analyses of RNA modifications, revealing preferential methylation of the 3′ region and differences in methylation levels among viral transcript classes(30–33). However, the methylation of the 5′ UTR has not been consistently detected using this approach. Given the structural complexity and the functional importance of this region, establishing its methylation status is essential to distinguish the respective contributions of RNA structure and modification to HIV-1 RNA fate.

Although RNA004 chemistry and improved basecalling algorithms have enhanced the accuracy of modification detection(34), sequencing depth remains a major limitation for the analysis of HIV-1 RNA in infected cells. The low abundance of viral transcripts, combined with the progressive loss of coverage towards the 5′ end inherent to dRNA-seq, limits the investigation of poorly represented isoforms and genomic regions. Selective enrichment of viral RNAs without altering their relative abundance could overcome these limitations, while recent advances in sample multiplexing, such as WarpDemuX, facilitate comparative analyses across infection stages and experimental conditions(35).

Here, we developed a targeted RNA capture approach to enrich native HIV-1 transcripts prior to multiplexed nanopore dRNA-seq, increasing viral sequencing depth 15-fold while preserving relative isoform abundance, m⁶A profiles, and polyA tail lengths. This enhanced coverage revealed a pronounced accumulation of short, prematurely 5′ LTR-polyadenylated transcripts in plasmid-transfected compared with infected cells. We also characterized HIV-1-host chimeric RNAs generated by transcriptional read-through and splicing(36, 37), complementing DNA-based integration site mapping(38) with a direct readout of transcriptionally active proviruses. Comparing 16 and 24 hours post-infection (hpi) uncovered coordinated remodeling during the transition to productive infection: chimeric transcription shifted from host-to-HIV to viral-to-host predominance, while while viral m⁶A modification frequencies declined to varying extents across sites and isoforms. Concomitantly, we observed pronounced 3′ polyA tail shortening specifically in unspliced and partially spliced RNAs, with virion-associated unspliced RNAs exhibiting even shorter tails than their cytoplasmic counterparts. Together, these findings establish targeted multiplexed dRNA-seq as a powerful approach to dissect HIV-1 transcript diversity, chimeric transcription, and dynamic epitranscriptomic and polyA tail remodeling.

## Results

### An efficient capture strategy to isolate HIV-1 transcriptome from infected cells

To enrich HIV-1 RNAs from infected SUP-T1 cells, we designed five 3′-biotinylated antisense DNA oligonucleotides targeting the viral 5′ UTR, upstream of the major splice donor site (SD), a sequence shared by all HIV-1 transcript isoforms **(Fig. 1A** and **Table 1**). Given the highly structured nature of the HIV-1 5′ UTR(12, 39–41), these probes were designed to target accessible loop regions while extending into adjacent structured sequences to promote RNA hybridization(42). Using these probes, we first optimized the HIV-1 RNA capture conditions by systematically evaluating buffer composition, starting material (cell lysate or extracted total RNA), denaturation temperature, number or probes and their concentration using RT-qPCR as a readout of capture efficiency (**Fig. S1A-C**). The optimized protocol consisted of direct probe hybridization in cell lysates using a formamide-containing buffer and a 3 min denaturation step at 90°C. Two capture strategies, using either two (2-Oligos) or five (5-Oligos) biotinylated probes, were subsequently scaled up for nanopore direct RNA sequencing (**Fig. 1B**).

**Fig 1.**
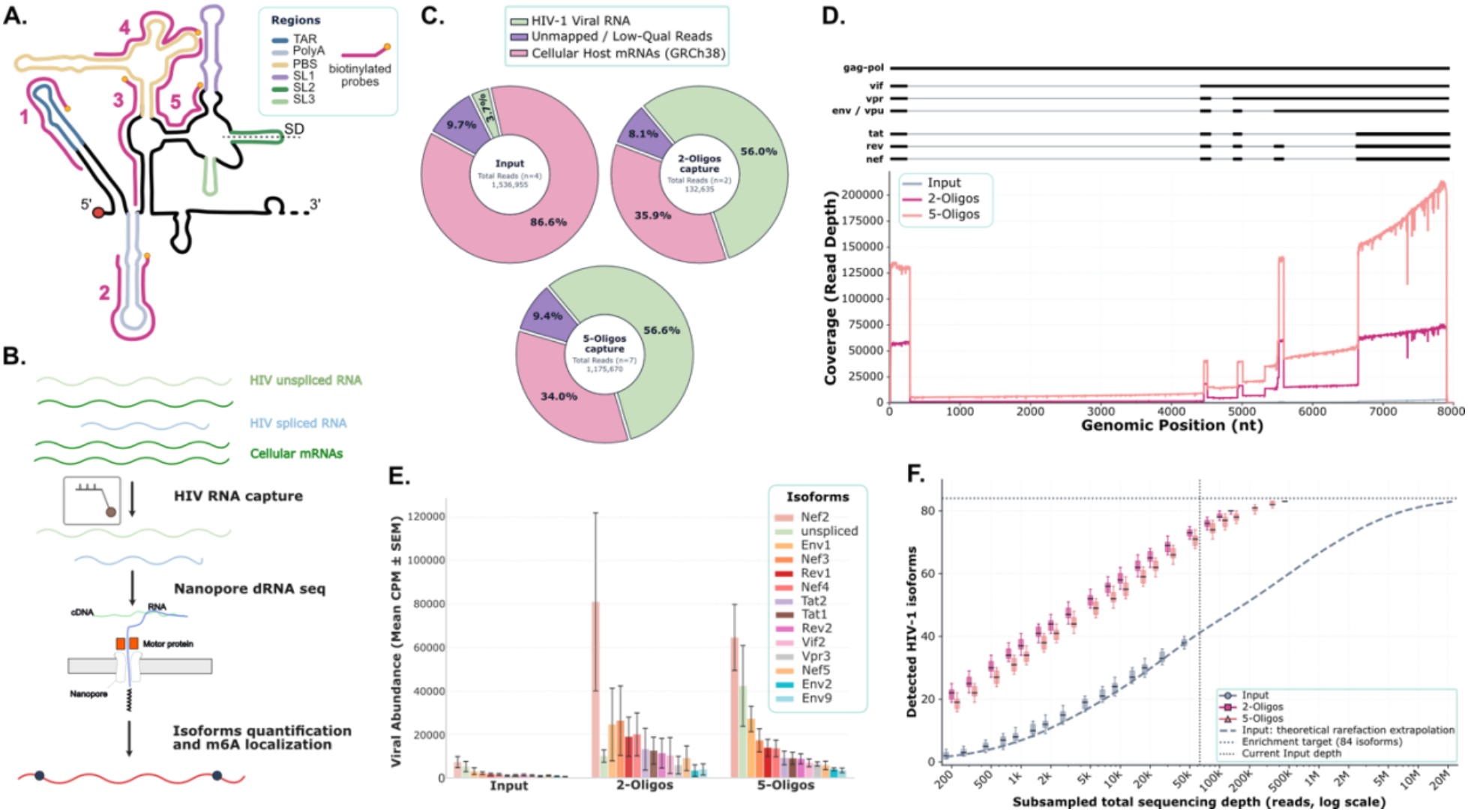
Targeted 5′UTR oligonucleotide capture enriches HIV-1 RNA isoforms for direct RNA sequencing. **A.** Secondary structure of the HIV-1 5′ UTR showing functional structural elements (TAR, PolyA hairpin, PBS, SL1-SL3), the major splice donor (SD), and hybridization target sites for biotinylated capture probes 1-5. **B.** Schematic workflow of 5′ UTR antisense oligonucleotide capture from infected cell lysates followed by Oxford Nanopore direct RNA sequencing (dRNA-seq). **C.** Composition of total sequenced reads across unenriched Input, 2-Oligos capture, and 5-Oligos capture libraries, categorized into HIV-1 viral RNA (green), human host mRNAs (GRCh38, pink), and unmapped or low-quality reads (purple). **D.** Top: Schematic representation of some HIV-1 transcripts exon-intron architecture (nt 1-8000). Bottom: Read coverage across the HIV-1 genome at 24 hpi for Input (grey), 2-Oligos (purple), and 5-Oligos (pink) libraries. **E.** Normalized viral isoform abundance (counts per million, CPM; mean ± SEM) across Input, 2-Oligos and 5-Oligos capture libraries for the 14 most abundant HIV-1 transcripts. **F.** Isoform detection sensitivity showing detected HIV-1 isoforms (≥1 read; median, IQR, and 10th-90th percentiles across 500 bootstrap subsamples) as a function of subsampled total sequencing library depth (log scale) at 24 hpi. The grey dashed curve shows the Poisson extrapolation for unenriched Input modeled from the empirical 84-isoform distribution (vertical dotted line denotes current Input depth) toward the 84-isoform capture repertoire (horizontal dotted line).

**Table 1.**
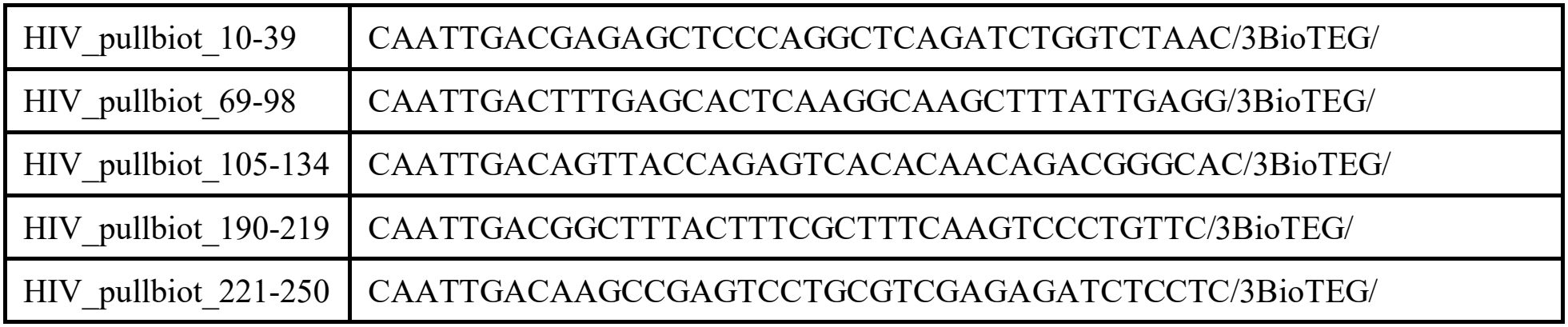
Sequence of the 3′-biotinylated antisense DNA oligonucleotides targeting the viral 5′UTR.

To evaluate enrichment efficiency, we compared the fraction of reads assigned to HIV-1 in input and capture libraries prepared from SUP-T1 cells at 24 h post-infection. Viral reads represented 3.7 % of total sequencing reads in the input libraries, increasing to 56 % and 56.6 % following enrichment with two and five probes, respectively (**Fig. 1C**). Both strategies thus increased the viral read fraction approximately 15-fold. The fraction of reads assigned to host mRNAs fell accordingly from 86.6% in the input to 35.9% and 34.0% after 2-Oligos and 5-Oligos capture, respectively. Alignment of viral reads to the HIV-1 reference genome revealed a coverage pattern reflecting the complex alternative splicing of viral transcripts (**Fig. 1D**). Although the absolute read depth was higher in the 5-Oligos condition, both capture strategies yielded highly similar coverage profiles. Coverage was highest towards the 3′ end of the viral genome, consistent with the 3′-to-5′ sequencing direction of nanopore dRNA-seq. A prominent coverage peak was observed at the 5′ end of the viral genome, corresponding to the first exon shared by all HIV-1 transcripts. Within the central and 3′ regions of the genome, abrupt increases in read coverage coincided with annotated splice acceptor sites, reflecting the inclusion of distinct exons in alternatively spliced viral transcripts. As expected, coverage was lower in the *gag-pol* region, which is retained exclusively in unspliced viral RNAs. The overall coverage profiles therefore recapitulated the known exonic organization of the HIV-1 transcriptome, with both capture strategies providing comparable representation of viral exonic regions.

We next examined how capture affected the representation of individual HIV-1 isoforms. All 14 most abundant isoforms shown in **Fig. 1E** had significantly higher mean counts per million reads (CPM) after capture than in the input. To assess isoform detection at matched sequencing depths, we subsampled the libraries and counted HIV-1 isoforms (**Fig. 1F**). At 10,000 total reads, both capture strategies detected approximately 55 isoforms, compared with 24 in the unenriched input. At 400,000 total reads, isoform detection in the capture libraries approached a plateau of 84 isoforms, suggesting that this was close to the maximum HIV-1 isoforms detectable in SUP-T1 cells under the conditions examined. The fitted curve for the input indicated that approximately 15-20 million total reads would be required to detect the same number of isoforms without enrichment (**Fig. 1F**).

Together, these results demonstrate that our capture strategy not only expands the repertoire of detectable HIV-1 transcript isoforms but also increases read support at the individual isoform level (**Fig. S1D**), thereby providing a basis for downstream analyses of transcript-specific features that require greater sequencing depth.

### Unbiased enrichment of spliced and unspliced HIV-1 transcripts

We next examined whether the pull-down procedure preferentially enriched specific HIV-1 RNA isoforms, potentially affecting their relative representation within the viral transcriptome. We first compared the relative abundance of the three major HIV-1 RNA classes between input and enriched samples (**Fig. 2A**). The 2-Oligos protocol resulted in a marked underrepresentation of unspliced transcripts (enrichment ratio of 0.36), while partially and fully spliced RNAs remained close to the input baseline (1.05 and 1.16, respectively). In contrast, the 5-Oligos pull-down yielded ratios of 1.10, 1.25, and 0.96, respectively, indicating a more balanced recovery across the three RNA classes. This observation was further supported by the analysis of individual isoform enrichment ratios, which were more narrowly distributed around the input baseline with the 5-Oligos strategy (**Supplementary Fig. S2B**). Importantly, the proportion of full-length reads remained comparable between input and enriched samples across the three major HIV-1 RNA classes, indicating that the capture procedure did not appreciably compromise viral RNA integrity (**Supplementary Fig. S2A**).

**Fig 2.**
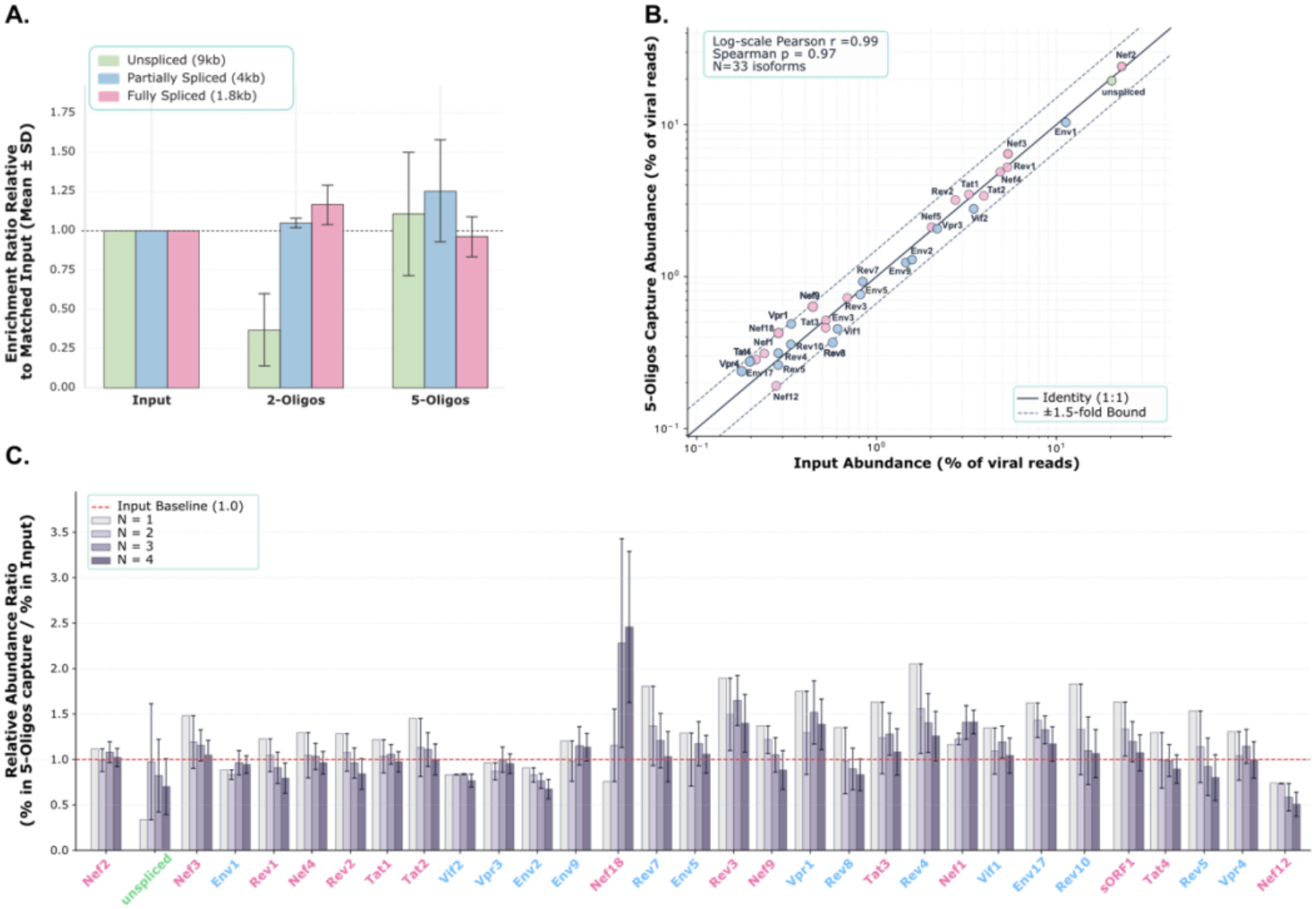
Five-oligonucleotide 5′UTR capture preserves native HIV-1 isoform stoichiometry across replicates. **A.** Relative abundance ratio of major HIV-1 splicing classes-unspliced (9 kb, green), partially spliced (4 kb, blue), and fully spliced (1.8 kb, pink) in 2-Oligos and 5-Oligos captures normalized to matched unenriched Input (reference = 1.0 ; mean ± SD). **B.** Log-scale comparison of relative isoform abundance (% of viral reads) between unenriched Input and 5-Oligos capture across individual HIV-1 isoforms, colored by splicing class. Solid line indicates identity (1:1); dashed lines denote ±1.5-fold bounds. **C.** Relative abundance ratio (% in capture divided by % in paired Input; mean ± SEM) across individual HIV-1 isoforms as biological replicates are cumulatively combined from *N* = 1 to *N* = 4 (light to dark purple bars). Isoforms are ordered by decreasing abundance, with x-axis labels colored by splicing class and the red dashed line denoting the unbiased Input baseline (1.0).

Given the more balanced recovery of the three viral RNA classes with the 5-Oligos strategy, we further assessed whether the capture approach preserved the relative abundance of individual HIV-1 transcript isoforms. Comparison of the relative abundance of 33 isoforms between input and 5-Oligos samples revealed a strong correlation over two orders of magnitude (r = 0.99; ρ = 0.97; Fig. 2B). The vast majority of isoforms fell within a 1.5-fold deviation from the identity line, irrespective of their relative abundance or splicing class. To further assess the reproducibility of isoform recovery following capture, we examined individual isoform enrichment ratios as a function of the number of replicates included in the analysis (**Fig. 2C**). Although individual isoforms exhibited varying degrees of over- or underrepresentation relative to their matched input samples, the inclusion of additional replicates improved the overall agreement between input and enriched samples. While approximately 68% of isoforms exhibited enrichment ratios within a 1.5-fold deviation from the input baseline when considering a single replicate, this proportion exceeded 90% when all four replicates were included. These observations suggest that a substantial proportion of the apparent isoform-specific enrichment bias may be attributable to experimental variability rather than systematic preferential recovery of particular viral isoforms. Collectively, these results indicate that the 5-Oligos capture strategy preserves the relative composition of the HIV-1 transcriptome at the individual isoform level, and highlight the importance of replicate analysis for robust quantitative characterization of viral transcript isoforms.

### Targeted 5′UTR enrichment preserves native HIV-1 m^6^A stoichiometry across splicing classes

Having established that the capture procedure largely preserves the relative composition of the HIV-1 transcriptome, we next investigated whether enrichment affects the detection and stoichiometry of m⁶A modifications in viral RNAs. We first compared the genomic distribution of m⁶A sites and their modification frequencies between input and 5-Oligos enriched samples at 24 h post-infection (**Fig. 3A**). Despite a nearly 12-fold increase in maximum read depth following capture (from 24,891 to 294,913 reads), both samples exhibited similar normalized coverage profiles and a highly concordant distribution of m⁶A sites. Consistent with previous HIV-1 m⁶A mapping studies(30–33), detected modifications were predominantly located within the 3′ region of the viral genome, with two prominent clusters observed between approximately 6,700 and 6,900 nt and between 7,700 and 7,900 nt.

**Fig 3.**
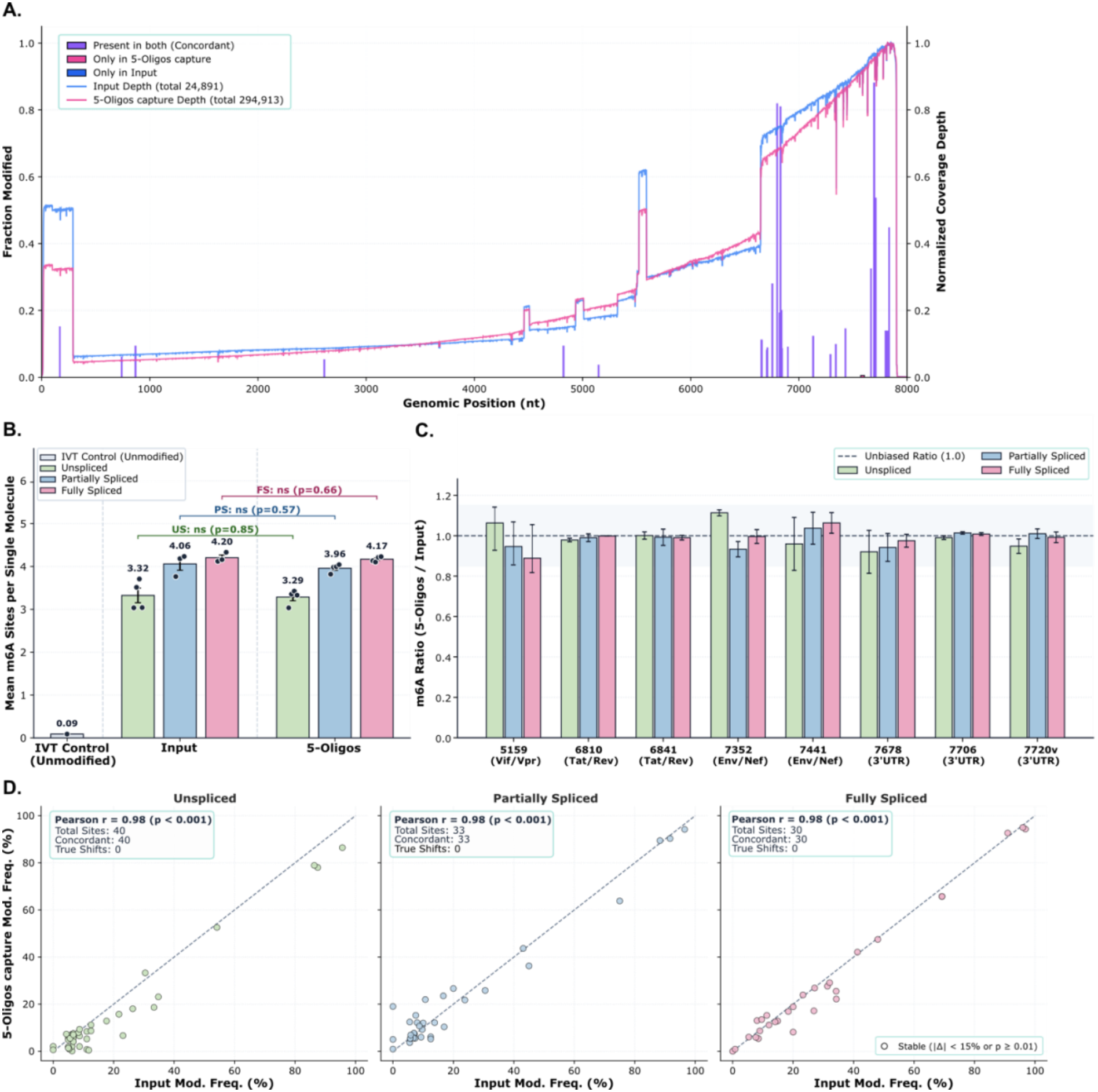
Targeted 5′UTR capture preserves native HIV-1 m⁶A stoichiometry across splicing classes. **A.** Genome-wide profile of m⁶A modification stoichiometry (fraction modified, left axis; vertical bars) and normalized read coverage (right axis; step lines) at 24 hpi in Input (blue) versus 5-Oligos capture (pink), with concordant sites shown in purple. B. Mean number of m⁶A sites per RNA molecule in unspliced (green), partially spliced (blue), and fully spliced (pink) HIV-1 transcripts before (Input) and after 5-Oligos capture. Unmodified IVT RNA serves as a negative control. Black dots indicate biological replicates. Statistical comparisons between input and enriched samples are indicated for each transcript class (ns, not significant). **C.** Ratio of m⁶A modification frequencies in 5-oligo–captured versus input RNA at eight canonical HIV-1 sites by splicing class (mean ± SD). The dashed line indicates equal frequencies (ratio = 1), with shading representing ±15% deviation. **D.** Site-specific m^6^A modification frequencies (%) comparing 24 hpi Input and 5-Oligos capture across unspliced, partially spliced, and fully spliced isoforms; sites were classified as concordant when exhibiting an absolute stoichiometric difference ∣Δm^6^A∣<15%∣ or Fisher’s exact test p≥0.01.

Within the 5′UTR, which has previously been reported to contain sites of m⁶A modification(26, 29), we initially detected an apparent low m⁶A signal at position A180 (**Fig. S3A**); however, this signal proved highly sensitive to the Dorado confidence threshold, dropping from 20.1% at a probability threshold of ≥0.80 to 15.2% at ≥0.90 and falling below the 3% detection cutoff (2.2%) at ≥0.99, whereas the m⁶A signal at the canonical DRACH site A7706 remained consistently high across all thresholds (90.5% to 85.5%; **Fig. S3A**). Notably, unmodified in vitro–transcribed (IVT) HIV-1 RNA produced a comparable apparent modification frequency at A180 (20.5% vs. 27.7% in WT), while introducing a point mutation at the adjacent nucleotide (C179G) abolished this signal (1.7%) without affecting six bona fide m⁶A sites (**Fig. S3B**). Furthermore, per-read modification probability distributions at A180 were virtually indistinguishable between WT viral RNA and unmodified IVT RNA, in stark contrast to the clear separation observed at A7706 (**Fig. S3C**). Finally, neither A180T nor C179G impaired viral RNA packaging in competition assays (∼99.5-100.9% relative to WT; all p > 0.1, **Fig. S3D**). Collectively, these findings identify the A180 signal as a sequence-dependent basecalling artifact and support the absence of detectable m⁶A within the HIV-1 5′UTR under our experimental conditions.

We next examined whether capture-based enrichment affected the number of m⁶A modifications per RNA molecule across the three major HIV-1 RNA classes (**Fig. 3B**). The mean number of m⁶A sites per molecule did not differ significantly between input and enriched samples, with values of 3.32 and 3.29 for US, 4.06 and 3.96 for PS, and 4.20 and 4.17 for FS transcripts, respectively (all p ≥ 0.57). The unmodified IVT control exhibited negligible methylation calls (0.09 sites per molecule). Notably, both conditions showed a progressive increase in m⁶A abundance from US to PS to FS transcripts, consistent with previously reported splicing class-dependent differences in HIV-1 RNA methylation(30–33).

To determine whether the preservation of mean m⁶A levels extended to individual modification sites, we calculated the ratio of modification frequencies between enriched and input samples at eight canonical HIV-1 m⁶A sites for each splicing class (**Fig. 3C**). Across all 24 sites–splicing class combinations, mean ratios ranged from approximately 0.89 to 1.11, remaining within ±15% of unity. The largest deviations were observed at positions 5158 and 7351, with no apparent systematic bias towards increased or decreased modification frequencies across splicing classes. We subsequently extended this analysis to the broader set of detected m⁶A sites by comparing individual modification frequencies between input and enriched samples within each splicing class (**Fig. 3D**). Strong correlations were observed for US (*r* = 0.98, *n* = 40 sites), PS (*r* = 0.98, *n* = 33 sites), and FS transcripts (*r* = 0.98, *n* = 30 sites), with all correlations reaching statistical significance (*P* < 0.001), and all sites classified as concordant. Collectively, these results demonstrate that targeted 5′UTR capture substantially increases viral RNA sequencing depth while largely preserving the distribution and stoichiometry of m⁶A modifications across the three major HIV-1 RNA classes.

### Comparison of viral RNA profiles between plasmid-based viral expression and virion infection

We next compared viral RNA profiles between two HIV-1 experimental models: SUP-T1 cells infected with VSV-G-pseudotyped HIV-1 virions (24 h post-infection)(43) and HEK293T cells transfected with the pDRNL4-3ΔEnv plasmid (36 h post-transfection)(12) (**Fig. 4A**). HIV-1 reads accounted for 5.1% and 0.7% of total reads in the respective input libraries, increasing to 53.1% and 47.6% following 5-Oligos capture (**Fig. 4A**). Thus, despite differences in initial viral RNA abundance, we obtained comparable proportions of HIV-1 reads in both experimental systems, providing a reliable workflow for comparative transcriptomic and epitranscriptomic analyses.

**Fig 4.**
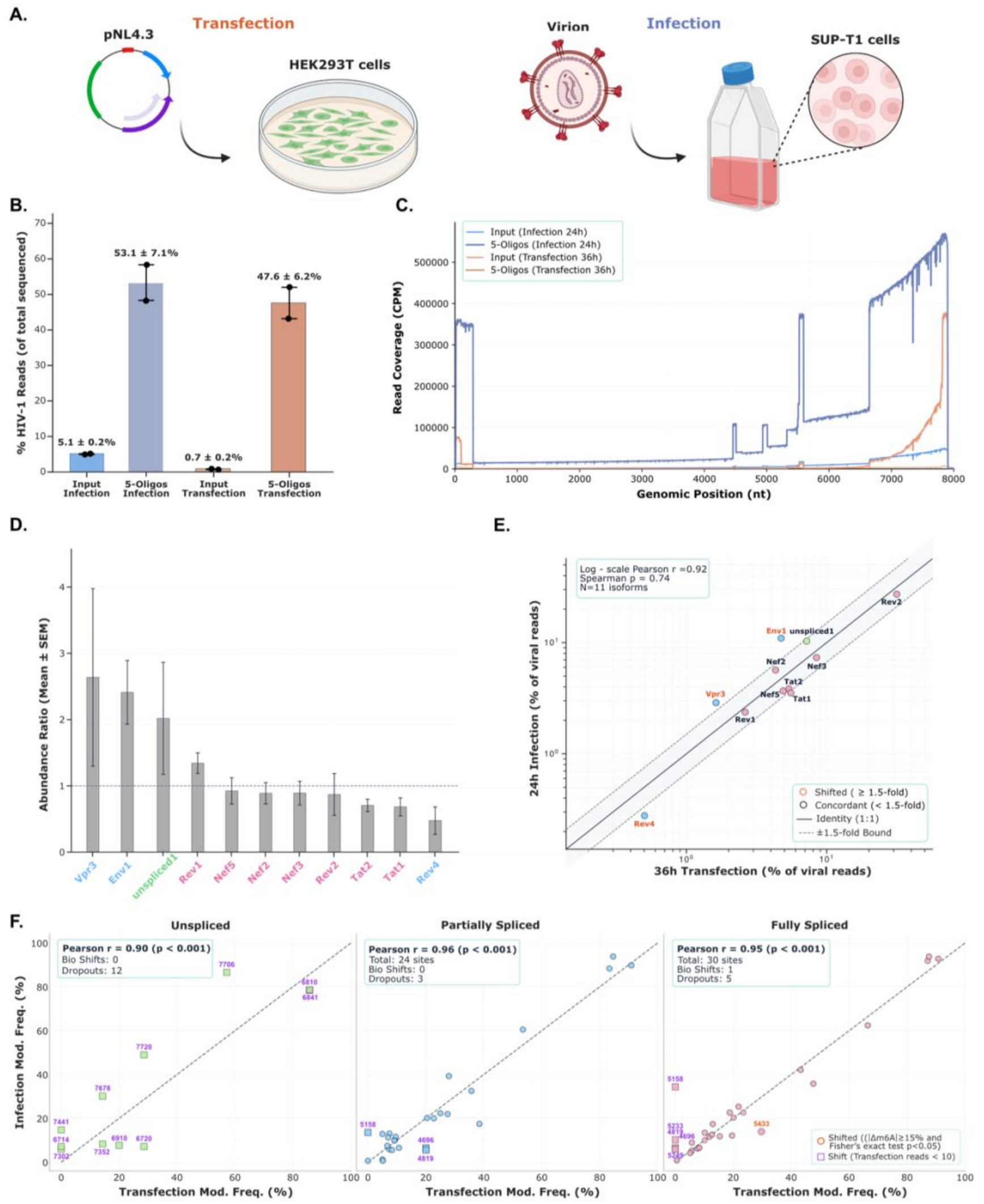
Comparison of 5′UTR capture efficiency, isoform abundance, and m⁶A stoichiometry between HIV-1 infection and plasmid transfection. **A.** Experimental workflow comparing plasmid transfection of pDRNL4-3ΔEnv in HEK293T cells (harvested at 36 h) and virion infection in SUP-T1 cells (harvested at 24 hpi) prior to 5′ UTR capture and dRNA-seq. **B.** Percentage of total sequenced reads mapping to HIV-1 in Input versus 5-Oligos capture from 24 hpi infection (blue) and 36 h transfection (orange; mean ± SD, individual replicates overlaid). **C.** Normalized viral read coverage (CPM) across the HIV-1 genome (nt 1–8000) comparing Input and 5-Oligos capture in infection (blue) versus transfection (orange). **D.** Relative abundance of 11 HIV-1 transcripts captured under both conditions, calculated as infection (24 hpi) / transfection (36 h) ratios (mean ± SEM). The dashed line indicates equal abundance. X-axis labels are colored by splicing class (green, unspliced; blue, partially spliced; pink, fully spliced). **E.** Log-scale comparison of relative isoform abundance (% of viral reads) between 36 h transfection and 24 hpi infection capture across *N* = 11 isoforms, colored by splicing class. Solid line indicates identity (1:1); grey shaded band denotes ±1.5-fold bounds, with isoforms shifting ≥1.5-fold labeled in orange. **F.** Site-specific m⁶A modification frequencies (%) comparing 36 h transfection and 24 hpi infection after 5-Oligos capture across unspliced, partially spliced, and fully spliced transcripts. Filled circles denote concordant sites, orange-outlined circles denote significant shifts (|Δm⁶A| ≥ 15% and Fisher’s exact test *p* < 0.001), and purple-outlined open squares denote low-coverage sites (<10 transfection reads).

Comparison of viral RNA coverage profiles revealed distinct distributions along the HIV-1 genome (**Fig. 4B**). Notably, transfected cells displayed markedly elevated read coverage over two approximately 100 Nt regions at both ends of the viral genome, corresponding to the repeat (R) regions of the HIV-1 LTRs. A minor fraction of reads (7.2%) extended beyond the 3′ LTR into the plasmid backbone (**Fig. 5A**), potentially reflecting transcriptional read-through or transcription initiated from the 3′ LTR promoter, as previously characterized(44). In contrast, examination of individual RNA molecules revealed a pronounced accumulation of short transcripts initiating at the canonical HIV-1 transcription start site and terminating predominantly at nucleotides 96–97, corresponding to the 5′ polyadenylation cleavage site (**Fig. 5B**). Quantification revealed that these short transcripts accounted for 47 % of viral RNA molecules in transfected cells, compared with only 6 % in infected cells (**Fig. 5C**), indicating that their accumulation was the major contributor to the elevated R-region coverage in transfected cells.

**Fig. 5.**
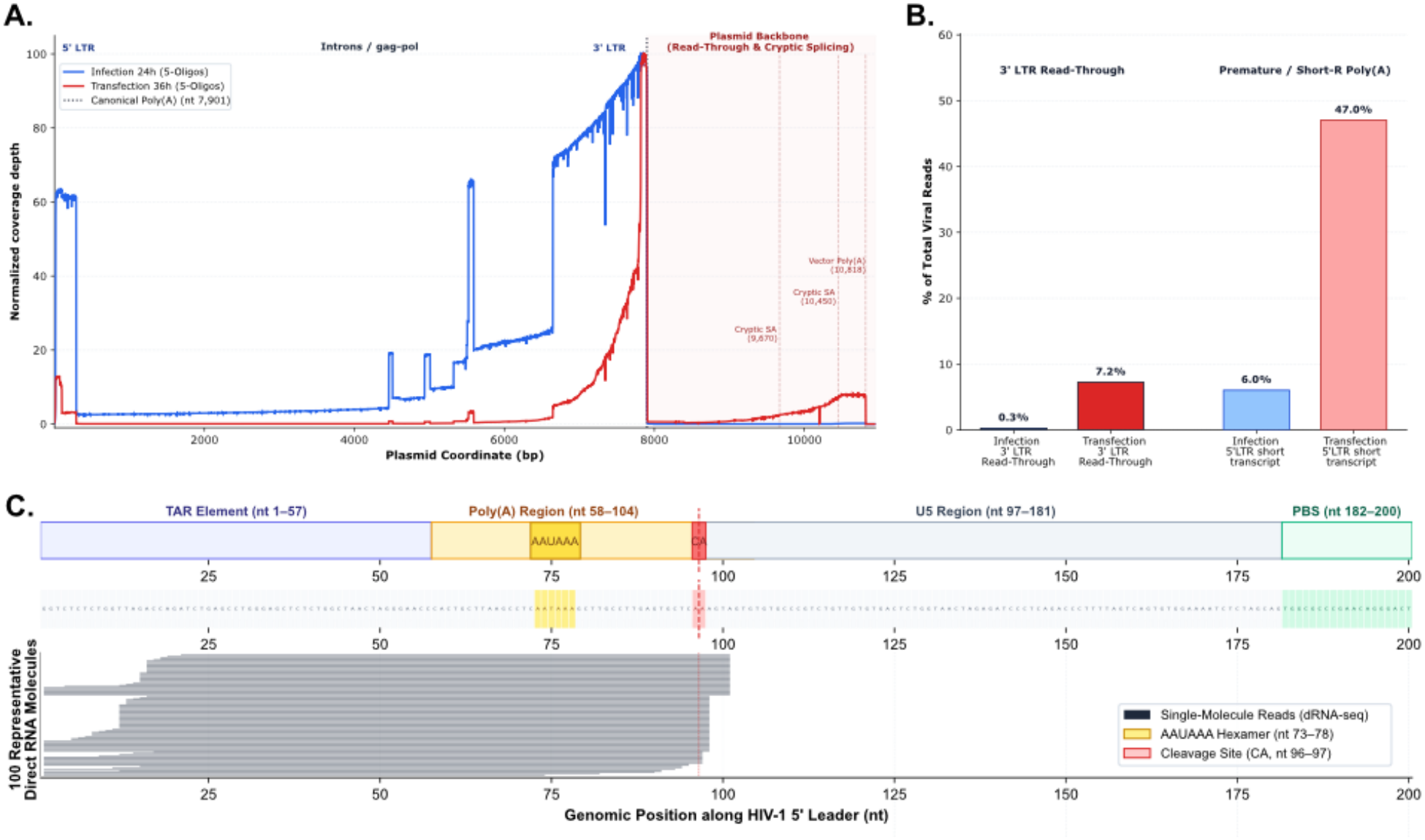
Alternative polyadenylation and plasmid read-through artifacts in HIV-1 transfection versus infection. **A.** Normalized read coverage across the proviral plasmid reference (bp 1-10,950) comparing 24 hpi infection (blue) and 36 h transfection (red) 5-Oligos capture. Vertical dashed lines indicate the canonical 3′ polyadenylation cleavage site (nt 7,901, black), cryptic splice acceptors (nt 9,670 and nt 10,450, red), and downstream vector polyA signal (nt 10,818, red). **B.** Percentage of viral reads exhibiting 3′ LTR read-through into the plasmid backbone or 5’LTR short transcript exhibiting premature termination at the 5′ R-region polyA site in 24 hpi infection versus 36 h transfection libraries. **C.** Top: Organization of the HIV-1 5′ leader (nt 1–200) showing TAR, the 5’PolyA region containing the AAUAAA hexamer (yellow), the CA cleavage site (red), U5, and the PBS (green). Bottom: Alignment of 100 representative single-molecule dRNA-seq reads mapping to the 5′ leader relative to the canonical CA cleavage site (red dashed line).

We then compared the relative abundance of the 11 most abundant HIV-1 RNA isoforms between the two conditions (**Fig. 4C**). While both systems expressed a similar repertoire of transcripts, Vpr3, Env1, and US RNA were relatively more abundant in infected cells, whereas several FS isoforms, including Tat1 and Nef2, were more abundant in transfected cells. Despite these differences, isoform abundances remained strongly correlated between the two conditions (r = 0.92; ρ = 0.74), with most isoforms falling within a 1.5-fold range (**Fig. 4D**).

Finally, we compared site-specific m⁶A modification frequencies across the three major HIV-1 RNA classes (**Fig. 4E**). Despite a bimodal methylation distribution, comprising three constitutively hypermethylated sites (∼80–95%) and numerous low-stoichiometry sites (< 35%), modification frequencies were highly correlated between infected and transfected cells (Pearson r = 0.90, 0.96 and 0.95 for US, PS and FS transcripts, respectively; all p < 0.001). Among well-covered positions (≥ 10 reads in both conditions), only A5433 in fully spliced transcripts differed significantly in methylation stoichiometry (≥15%, p < 0.01). Low coverage (< 10 reads) in transfected cells, affecting several sites including all 13 evaluated unspliced positions, likely accounted for the greater scatter in the US class and the apparent reduction or absence of methylation at several sites, although context-dependent variation variation between the two experimental systems cannot be excluded.

Together, these results reveal differences in HIV-1 transcript isoform abundance and localized m⁶A stoichiometry between plasmid-based viral expression and virion infection, potentially reflecting differences in cellular environment, viral gene expression kinetics, and transcriptional regulation.

### Detection of chimeric HIV-1-host transcripts enables RNA-based mapping of putative proviral integration loci

The detection of HIV-1 transcripts extending beyond the 3′ LTR into the plasmid backbone in transfected cells prompted us to investigate whether analogous transcriptional events could be detected in infected cells and exploited to infer the genomic location of integrated proviruses. Analysis of dRNA-seq reads from infected SUP-T1 cells identified chimeric transcripts containing both HIV-1 and human sequences (**Fig. 6A**). While 78 chimeric reads were detected in the unenriched input libraries, 1,366 were identified following 5-oligo capture, representing a 17.5-fold increase in the number of detected chimeric transcripts. The relative abundance of chimeric reads among HIV-1 reads remained comparable between input and enriched libraries (0.23% and 0.20%, respectively). In total, 1,575 chimeric HIV-1–host reads were identified across all infection libraries.

**Fig 6.**
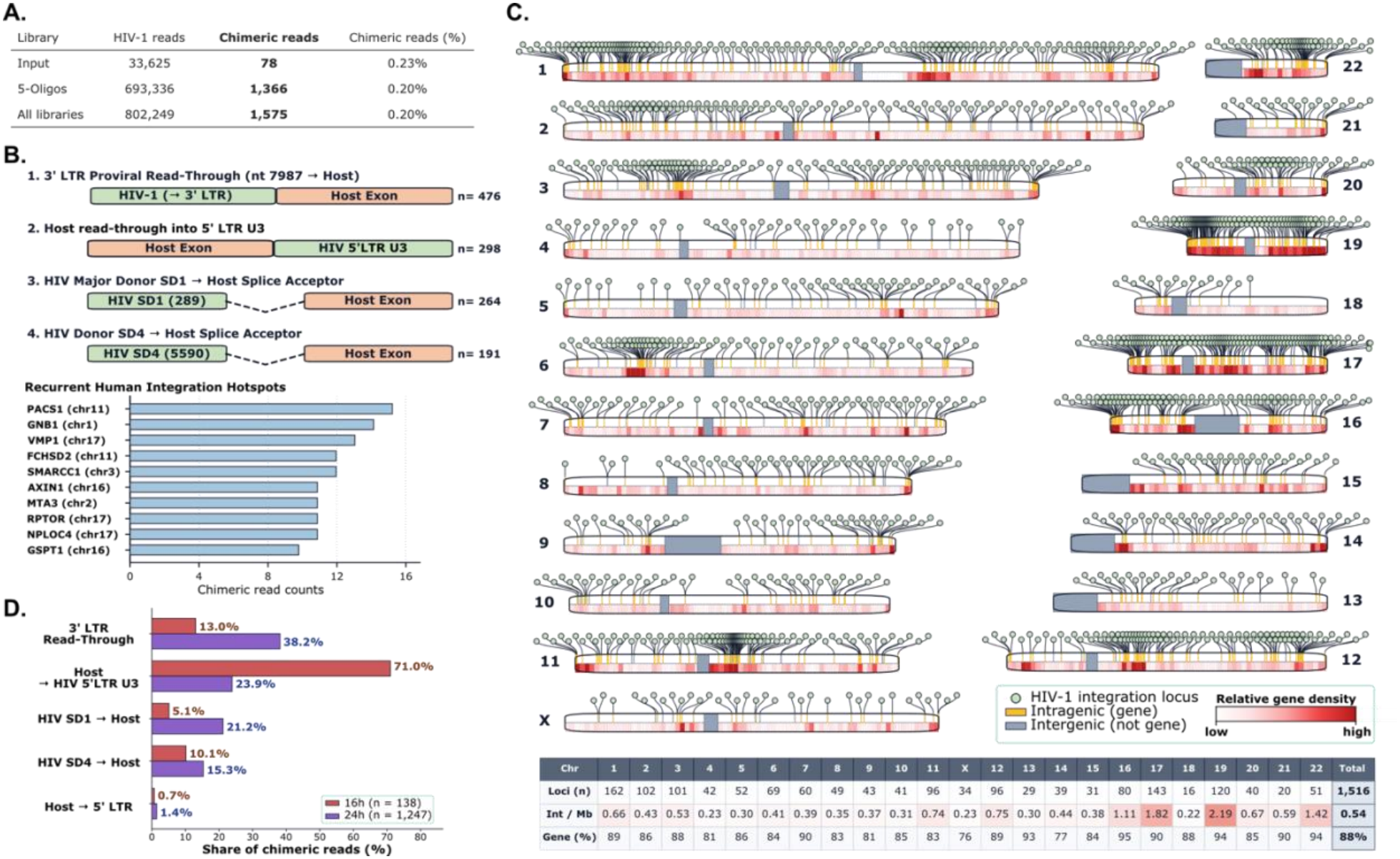
Detection of chimeric host-HIV-1 transcripts and genome-wide proviral integration landscape from 5′ UTR-enriched dRNA-seq. **A.** (A) Number and proportion of HIV-1-host chimeric reads relative to total HIV-1 reads in input, 5-oligo capture and all pooled infection libraries (input, 5-oligo and 2-oligo). **B.** Top: Schematic of the four major host-HIV-1 chimeric transcript architectures. Bottom: Top 10 recurrent host integration genes ranked by number of chimeric read counts. **C.** Top: Karyogram of human chromosomes 1-22 and X showing HIV-1 integration loci at 24 hpi (*n* = 1,516 clusters within ±100 bp windows, ≥ 1 read support). Green circles mark integration loci, internal ticks indicate intragenic (yellow) versus intergenic (grey) insertions, grey blocks denote centromeres and acrocentric p-arms, and chromosomal heatmaps indicate gene density in 2 Mb bins. Bottom: Chromosome-by-chromosome summary of HIV-1 integration loci, integration density per accessible megabase Int / Mb (excluding centromeres and acrocentric p-arms), and percentage of intragenic insertions (Gene (%)). **D.** Percentage of chimeric reads at 16 hpi (*n* = 138, red) and 24 hpi (*n* = 1,247, purple) categorized by chimeric transcript architectures as represented in B.

Examination of the viral-host junctions revealed four predominant chimeric transcript architectures (**Fig. 6B**). The most abundant class corresponded to HIV-1 transcripts extended beyond the viral 3′ LTR into flanking host sequences (476 reads). The remaining major classes were host transcripts extended into the HIV-1 5’LTR U3 (298 reads), or resulted from splice junctions connecting viral splice donors SD1 and SD4 to host splice acceptors (264 and 191 reads, respectively). Together, these four architectures accounted for 78.0% of the detected chimeric reads. Several host genes were recurrently represented among chimeric transcripts, including PACS1, GNB1, VMP1, FCHSD2 and SMARCC1, each supported by at least 11 distinct chimeric reads.

Mapping the host-derived sequences to the human genome and clustering genomic coordinates within ±100 bp windows identified 1,516 putative proviral integration loci distributed across all autosomes and chromosome X (**Fig. 6C**). Although chromosome 1 contained the largest number of detected loci (162), normalization to accessible chromosome length revealed the highest densities on chromosomes 19, 17, 22 and 16, with 2.19, 1.82, 1.42 and 1.11 loci per Mb, respectively, compared with a genome-wide average of 0.54 loci per Mb (**table** **Fig. 6C**). Moreover, 87.7% of the inferred loci mapped within annotated host genes. This distribution is consistent with the previously established preference of HIV-1 for integration within transcriptionally active genes and gene-rich chromosomal regions, as well as the preferential targeting of chromosomes 16, 17, 19 and 22(38, 45).

We next examined whether the relative distribution of chimeric HIV-1–host transcript architectures changed as infection progressed (**Fig. 6D**). At 16 hpi, the chimeric RNA population was largely dominated by transcripts in which host sequences were read-through into the HIV 5’LTR U3, accounting for 71.0% of chimeric reads compared with 23.9% at 24 hpi. Conversely, the proportion of transcripts extending beyond the viral 3′ LTR into host sequences increased from 13.0% to 38.2%, while that of transcripts spliced from viral splice donors SD1 and SD4 to host splice acceptors increased from 5.1% to 21.2% and from 10.1% to 15.3%, respectively. Together, these changes reveal a marked temporal shift from predominantly host-to-viral chimeric transcripts at 16 hpi towards a predominance of viral-to-host chimeric transcripts at 24 hpi.

Together, these results indicate that targeted 5′UTR enrichment, in addition to facilitating the characterization of viral RNA splicing and m⁶A modification profiles, increases the recovery of chimeric HIV-1-host transcripts and provides complementary RNA-based information on the genomic distribution of transcriptionally active proviruses.

### Temporal profiling reveals site- and isoform-specific changes in HIV-1 m⁶A modification frequencies during infection

Given the low abundance of viral transcripts during the early stages of HIV-1 infection, we next applied our 5-Oligos capture enrichment procedure to investigate changes in the viral transcriptome and epitranscriptome between 16 and 24 h post-infection (**Fig. 7A**). While fewer than 2,000 HIV-1 reads were recovered from input samples at either time point, enrichment yielded approximately 30,000 and 103,000 viral reads at 16 and 24 hpi, respectively (**Fig. 7B**). Despite this difference in sequencing depth, genome-wide coverage profiles showed similar overall distributions, with local differences in regions associated with alternatively spliced viral exons.

**Fig 7.**
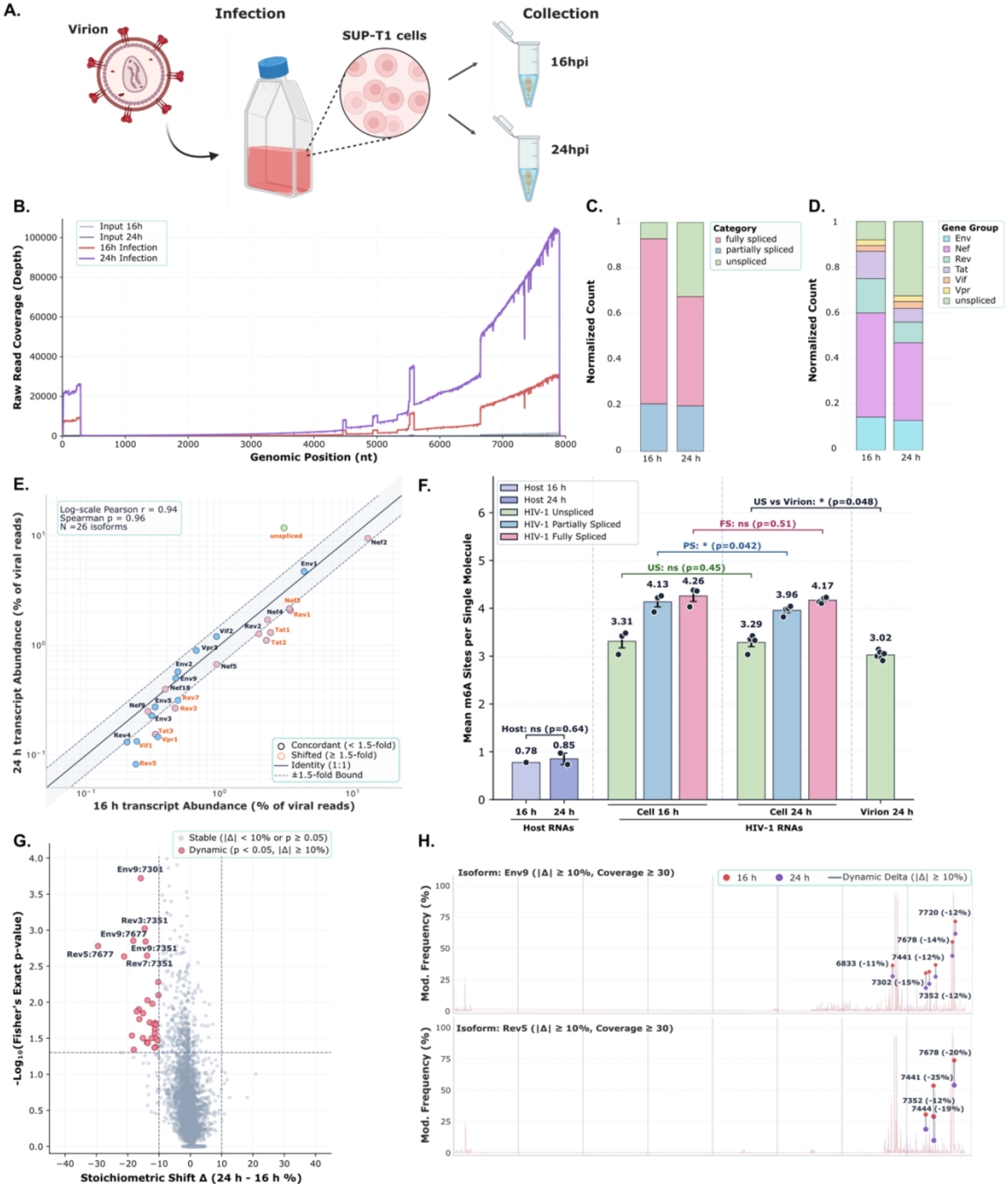
Temporal dynamics of HIV-1 isoform expression and site-specific m⁶A stoichiometry between 16 h and 24 h post-infection. **A.** Experimental workflow for SUP-T1 virion infection harvested at 16 hpi or 24 hpi prior to 5′ UTR capture and dRNA-seq. **B.** Raw read coverage across the HIV-1 genome at 16 hpi (red) and 24 hpi (purple) for 5-Oligos capture (coloured lines) and matched Inputs (grey lines). **C, D.** Normalized transcript counts at 16 hpi and 24 hpi grouped by major splicing class (unspliced, partially spliced, fully spliced) (**C**) and encoded viral protein family (**D**). **E.** Log-scale comparison of relative isoform abundance (% of viral reads) between 16 hpi (*N* = 3) and 24 hpi (*N* = 3) across *N* = 26 isoforms, colored by splicing class. Solid line indicates identity (1:1); grey shaded band denotes ±1.5-fold bounds, with isoforms shifting ≥ 1.5-fold labeled in orange. **F.** Mean number of m⁶A sites per RNA molecule in host cellular mRNAs (input) and in unspliced (green), partially spliced (blue), and fully spliced (pink) HIV-1 RNAs at 16 and 24 hpi (5-Oligos capture), and in virion-associated unspliced RNAs at 24 hpi. Black dots indicate biological replicates. Statistical comparisons are indicated (ns, not significant; P < 0.05, indicated by an asterisk). **G.** Volcano plot of isoform- and site-specific stoichiometric shifts (Δ = 24 h − 16 h %, x-axis) versus statistical significance (−log₁₀ Fisher’s exact test *p*-value, y-axis). Dynamic sites (*p* < 0.05 and |Δ| ≥ 10%) are highlighted in pink; stable sites are shown in grey. **H.** Position-resolved m⁶A modification profiles at 16 hpi (burgundy) versus 24 hpi (purple) for Env9 (top) and Rev5 (bottom), highlighting sites meeting coverage (≥ 30 reads) and stoichiometric shift (|Δ| ≥ 10%) thresholds.

Analysis of viral transcriptome composition revealed a marked shift in the relative abundance of the three major HIV-1 RNA classes between 16 and 24 hpi (**Fig. 7C and D**). The proportion of FS transcripts decreased from approximately 72% to 48%, whereas the US RNA increased from 8% to 33%. PS transcripts remained relatively stable at approximately 20%. At the individual isoform level, the relative abundances of 26 HIV-1 transcripts remained strongly correlated between the two time points (*r* = 0.94; *ρ* = 0.96), although several isoforms exhibited changes exceeding 1.5-fold (**Fig. 7E**). US RNA showed the largest relative increase, whereas several FS isoforms, including Nef3, Tat1, Tat2, and Rev1, decreased in relative abundance. These changes are consistent with the temporal regulation of HIV-1 alternative splicing from predominantly FS regulatory transcripts towards increasing accumulation of US RNA, as previously described(5).

We next examined whether these changes in transcriptome composition were accompanied by alterations in m⁶A modification profiles. Analysis of shared m⁶A hotspots revealed modest but significant decreases in modification frequencies between 16 and 24 hpi across all three viral RNA classes: US (from 24.2% to 22.5%; *P* = 0.008), PS (from 31.0% to 28.1%; *P* = 0.014), and FS transcripts (from 34.1% to 32.1%; *P* = 0.049) (**Fig. S5A**). However, at the single-molecule level, the mean number of m⁶A sites per transcript did not change significantly in host RNAs or in US and FS HIV-1 transcripts, with only PS transcripts exhibiting a modest reduction (from 4.13 to 3.96; *P* = 0.042) (**Fig. 7F**). Notably, virion-associated unspliced RNAs carried fewer m⁶A sites per molecule than their intracellular counterparts at 24 hpi (3.02 versus 3.29; *P* = 0.048), consistent with previous reports(30, 31). The relatively limited changes in overall methylation at the splicing-class level raised the possibility that more pronounced changes might occur at the individual isoform level.

To investigate this possibility, we compared site-specific m⁶A modification frequencies at the isoform level (**Fig. 7G**). Notably, all sites meeting our criteria for differential methylation exhibited reduced modification frequencies at 24 hpi. The largest decreases reached approximately 30 %, with pronounced reductions observed at positions 7351 and 7677 in several isoforms, including Env9, Rev3, Rev5, and Rev7. Examination of the m⁶A modification profiles of Env9 and Rev5 further illustrated that these changes occurred at multiple positions within individual viral transcripts (**Fig. 7H**). Six sites in Env9 showed reductions ranging from 11 to 15%, whereas four sites in Rev5 exhibited reductions ranging from 12 to 25 %, all located within the 3′ region of the viral genome.

Finally, we investigated whether temporal changes in m⁶A modification frequencies were associated with changes in HIV-1 transcript isoform abundance (**Fig. S5B**). Across 25 viral isoforms, mean m⁶A modification frequencies decreased by approximately 2–5.5 percentage points between 16 and 24 hpi, while changes in relative transcript abundance varied considerably. No significant correlation was observed between changes in mean m⁶A modification frequencies and the corresponding log₂ fold changes in relative isoform abundance (*r* = −0.05, *P* = 0.804; *ρ* = −0.01, *P* = 0.974).

Together, these results reveal modest temporal decreases in HIV-1 m⁶A modification frequencies, with more pronounced reductions at specific sites within individual isoforms, despite relatively stable methylation levels per RNA molecule. These changes did not correlate with variations in relative viral isoform abundance.

### Temporal profiling reveals HIV-1 polyA tail shortening during infection progression and its association with changes in transcript isoform abundance

Beyond the characterization of transcript isoforms and RNA modifications, nanopore direct RNA sequencing enables the estimation of polyA tail length at the single-molecule level from the raw ionic current signal. Taking advantage of the increased viral RNA sequencing depth provided by our capture procedure, we next investigated whether progression of HIV-1 infection was accompanied by changes in viral RNA polyA tail length. Analysis of captured HIV-1 transcripts revealed a broad distribution of polyA tail lengths at both time points, with the global median decreasing from 131 nt at 16 hpi to 118 nt at 24 hpi (**Fig. 8A**). These temporal differences were more pronounced when transcripts were examined by splicing class (**Fig. 8B**). At 16 hpi, US transcripts exhibited the longest median polyA tails (186 nt), followed by PS (159 nt) and FS transcripts (118 nt). At 24 hpi, median polyA tail lengths decreased to approximately 138, 116, and 100 nt, respectively. The reduction in median polyA tail length was significant across all three splicing classes, reaching 48, 43, and 18 nt in US, PS, and FS transcripts, respectively. In virions, the median polyA tail length of unspliced HIV-1 RNA was further reduced to 130 nt, suggesting a reduced representation of RNA molecules with longer polyA tails in virions.

**Fig 8.**
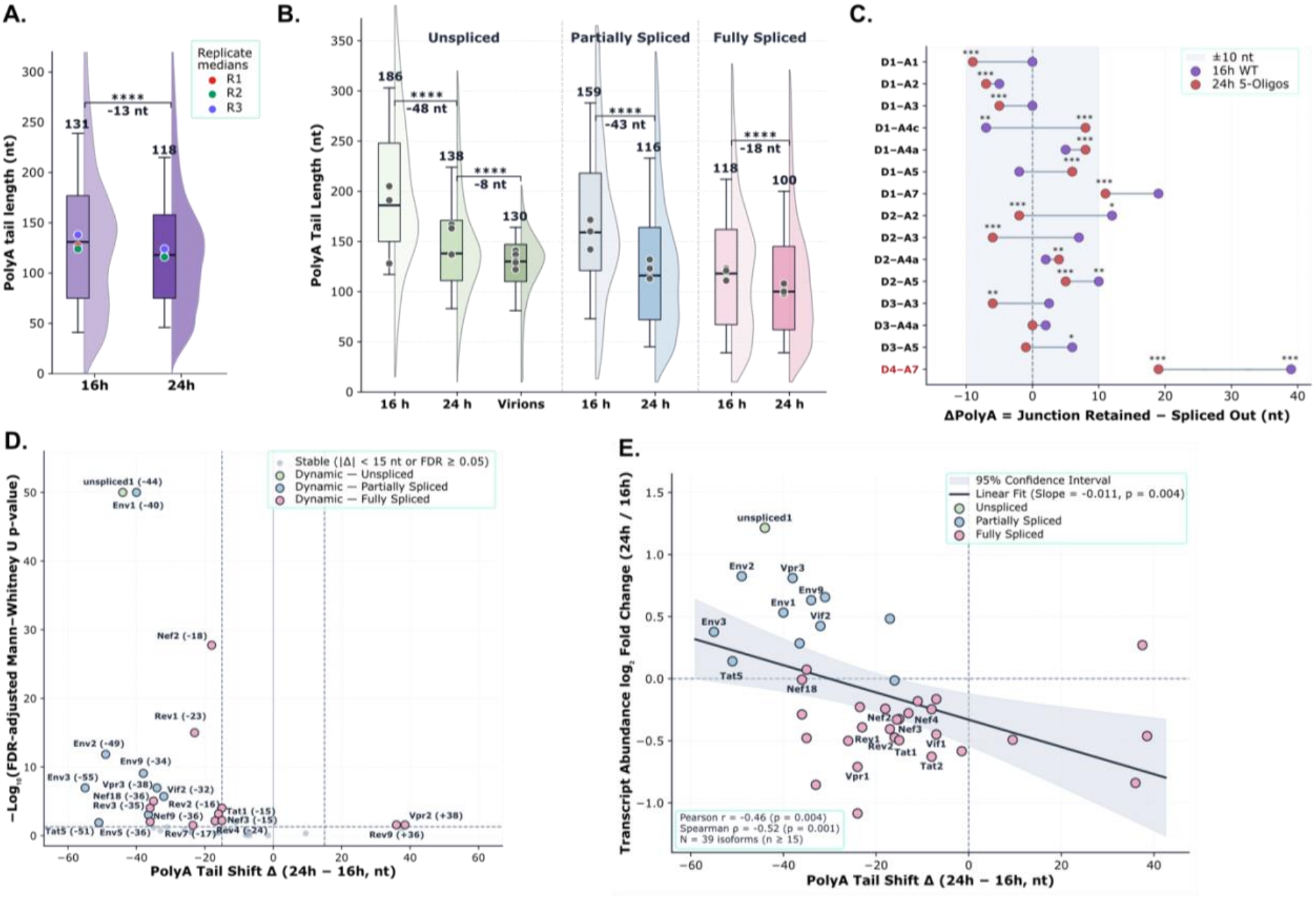
Post-transcriptional polyA tail dynamics across HIV-1 splicing classes, splice junctions, and virions. **A.** Global distribution of single-molecule polyA tail lengths of captured HIV-1 transcripts (5-Oligos) at 16 and 24 hpi, estimated from the Dorado pt tag. Half-violin plots show density distributions truncated at the 99th percentile, with boxplots displaying the median and interquartile range (25th–75th percentiles) and whiskers extending to the 10th and 90th percentiles. Pooled median polyA tail lengths (nt) are indivated, and filled circles represent individual biological replicate medians (n = 3). Differences in median tail length are annotated below the comparison brackets. Statistical significance was assessed using two-sided Mann–Whitney U tests with Benjamini–Hochberg correction for multiple comparisons (****, adjusted P < 0.0001). **B.** PolyA tail length distributions grouped by HIV-1 transcript splicing class: unspliced (green), partially spliced (blue) and fully spliced (pink), at 16 hpi (lighter shading) and 24 hpi (darker shading), alongside unspliced HIV-1 RNA from cell-free virions collected at 24 hpi (n = 6 libraries). Graphical conventions and statistical annotations are as described in A. **C.** Dumbbell plot showing the effect of intron retention on median polyA tail length (ΔPolyA = median_retained − median_spliced out, nt) across major HIV-1 splice junctions (*n* ≥ 50 reads per state) at 16 hpi (purple) and 24 hpi (burgundy). Shaded region marks ±10 nt; significance was determined by Benjamini–Hochberg FDR-adjusted two-sided Mann–Whitney *U* test (* *p*_adj < 0.05, *p*_adj < 0.01, *** *p*_adj < 0.001; ns, not significant). **D.** Volcano plot of isoform-level median polyA tail shifts (Δ = 24 h − 16 h, nt) versus -log₁₀ (FDR-adjusted Mann–Whitney *U p*-value) for transcripts with *n* ≥ 15 reads at both timepoints. Dashed lines mark thresholds for dynamic isoforms (|ΔPolyA| ≥ 15 nt and *p*_adj < 0.05), colored by splicing class. **E.** Correlation between isoform-level polyA tail shifts (Δ, 24 h − 16 h, nt) and transcript abundance log₂ fold change (24 h / 16 h) across *N* = 39 paired isoforms (*n* ≥ 15 reads), with linear regression fit and 95% confidence interval.

Given the differences in polyA tail length across splicing classes, we next examined whether the retention of individual viral introns was associated with differences in polyA tail length (**Fig. 8C**). For each major splice junction, we calculated the difference in median polyA tail length between transcripts retaining the corresponding intron and those in which it was spliced out. For most junctions, differences remained within approximately ± 10 nt, although several associations reached statistical significance. The largest difference was observed for the D4–A7 intron, whose retention was associated with longer polyA tails at both 16 hpi (+ 39 nt) and 24 hpi (+ 19 nt; both adjusted P < 0.001). Retention of the D1-A7 intron was also associated with longer polyA tails (+ 19 and + 11 nt, respectively), although this difference was statistically significant only at 24 hpi. These observations indicate that differences in viral RNA polyA tail length are associated not only with the overall splicing class but also with specific viral splicing patterns.

We subsequently examined temporal changes in polyA tail length at the individual isoform level (**Fig. 8D**). Most isoforms exhibiting significant changes in median polyA tail length (Δ ≥ 15 nt; FDR-adjusted P < 0.05) showed a reduction between 16 and 24 hpi. Among partially spliced transcripts, pronounced reductions were observed for Env3 (-55 nt), Env2 (-49 nt), Env1 (-40 nt), Tat5 (-51 nt) and Vpr3 (-38 nt), while unspliced RNA exhibited a reduction of 44 nt. Several fully spliced isoforms also displayed substantial shortening, including Nef18 (-36 nt), and Rev3 (-35 nt). In contrast to this predominant trend, two fully spliced isoforms, Vpr2 and Rev9, exhibited increases in median polyA tail length of 38 and 36 nt, respectively, highlighting the isoform-specific nature of temporal changes in viral RNA polyadenylation.

We next investigated whether changes in polyA tail length were associated with changes in relative HIV-1 transcript isoform abundance (**Fig. 8E**). Across 39 viral isoforms, we observed a negative correlation between the change in median polyA tail length and the corresponding log₂ fold change in relative transcript abundance between 16 and 24 hpi (r = −0.46, P = 0.004; ρ = −0.52, P = 0.001). In particular, US RNA and several partially spliced isoforms, including Env1, Env2, Env3, and Vpr3, increased in relative abundance despite substantial reductions in polyA tail length. Thus, in contrast to the temporal changes in m⁶A modification frequencies, changes in viral RNA polyA tail length were significantly associated with changes in relative isoform abundance.

Together, these results reveal a predominant shortening of HIV-1 RNA polyA tails between 16 and 24 hpi, with distinct temporal dynamics across viral splicing classes and individual transcript isoforms. This shortening was associated with changes in relative transcript isoform abundance, with virion-associated unspliced RNA exhibiting shorter median polyA tails than its intracellular counterparts.

## Discussion

Here, we developed a targeted RNA capture method for nanopore dRNA-seq that increased HIV-1 transcriptome read depth approximately 15-fold. The method uses five biotinylated probes targeting a sequence in the 5′ UTR shared by all HIV-1 transcript isoforms. Capture preserved RNA integrity and introduced no detectable bias in relative isoform abundance, m⁶A detection or polyA tail length estimates. Consistent with previous studies employing dRNA-seq, the m⁶A sites identified here predominantly clustered near the 3′ end of the HIV-1 genome(30–33). Even after enrichment, no significant m⁶A sites were detected in the 5′ UTR, where earlier antibody-based mapping suggested m⁶A enrichment(26, 29). The increased sequencing depth provided by our capture approach enabled us to extend transcriptomic and epitranscriptomic analyses to experimental context with low HIV-1 transcript abundance, including plasmid-derived transcripts, rare HIV-1-host chimeric RNAs and viral transcripts expressed during the early stages of infection.

Comparison of plasmid-derived and infection-derived HIV-1 transcriptomes revealed a pronounced accumulation of short transcripts prematurely polyadenylated at the 5′ LTR in transfected HEK293T cells compared with infected SUP-T1 cells. Premature cleavage and polyadenylation at the HIV-1 5′ LTR is a previously characterized process, regulated by U1 snRNP binding to the downstream major splice donor site and by the secondary structure of the polyadenylation hairpin within the R region(46–48). The observed difference may reflect cell-type-specific transcriptional and RNA-processing mechanisms and/or the distinct DNA contexts of viral transcription (episomal plasmid versus integrated provirus), whose respective contributions cannot be disentangled in our experimental setting.

Beyond its influence on viral RNA processing, the genomic context of proviral transcription is reflected in the generation of HIV-1–host chimeric RNAs, whose characterization was facilitated by our capture approach. The predominance of intragenic loci and their non-uniform chromosomal distribution in our dataset are consistent with previously established features of the HIV-1 integration landscape(38, 45). The generation of chimeric transcripts through transcriptional read-through and splicing between viral and cellular sequences has previously been documented in productively and latently infected cells(49, 50). Interactions between host and proviral transcription have been implicated in the regulation of HIV-1 gene expression and latency(51, 52), while HIV-1-mediated deregulation of cellular genes through chimeric transcription has been implicated in the persistence of infected cells(53), consistent with earlier studies linking specific proviral integration sites to infected-cell clonal expansion(54, 55). The ability to identify transcriptionally represented proviral integration loci through chimeric RNA analysis complements conventional DNA-based integration site mapping and may provide insights into how the genomic context of proviral integration influences HIV-1 transcriptional activity and the establishment and maintenance of latency.

To investigate the dynamics of HIV-1 RNA metabolism during the first replication cycle, we compared the viral transcriptome at 16 and 24 hpi, before and after the expected onset of virion production. In SUP-T1 cells, all major viral transcript classes become detectable by approximately 15 hpi, with particle release beginning around 18 hpi(43). These time points are thus expected to capture distinct stages of viral gene expression, with low levels of viral proteins including Tat and Rev at 16 hpi and established productive infection supporting structural protein synthesis, genome packaging and virion release at 24 hpi(43).

Interestingly, the relative distribution of chimeric HIV-1–host transcripts changed markedly between 16 and 24 hpi, with host-to-HIV chimeric transcripts predominating at the earlier time point and viral-to-host chimeric transcripts becoming more abundant at 24 hpi. This shift may reflect changes in the relative contributions of cellular and viral promoters to chimeric transcription as infection progresses. At 16 hpi, when Tat is expected to be largely absent, transcription originating from cellular promoters may constitute a major source of chimeric RNAs. By 24 hpi, the accumulation of Tat, which promotes the release of promoter-proximally paused RNA polymerase II into productive elongation, may account for the increased contribution of viral-to-host transcription(56, 57). Such changes are consistent with the previously established interplay between cellular and proviral transcription in the regulation of HIV-1 gene expression(51, 52). Although the contribution of Tat to the observed changes remains to be established, our findings highlight the dynamic nature of chimeric transcription during HIV-1 infection.

In addition to these changes in chimeric transcription, our temporal analysis revealed changes in the epitranscriptomic properties of HIV-1 RNAs. While m⁶A modification frequencies at shared hotspots decreased modestly between 16 and 24 hpi across the three major viral RNA classes, the mean number of m⁶A sites per RNA molecule remained relatively stable, with more pronounced reductions occurring at specific sites within individual transcript isoforms. Although changes in host mRNA methylation have been reported during HIV-1 infection(58) and latency reversal(59), we detected no overall change in the mean number of m⁶A sites per cellular mRNA molecule between these time points. This observation suggests that the changes in viral RNA methylation are unlikely to result solely from a global alteration of cellular m⁶A homeostasis, although changes affecting individual cellular transcripts cannot be excluded. Several non-mutually exclusive mechanisms could underlie the site- and isoform-specific changes in viral RNA methylation. One hypothesis is that the temporal regulation of HIV-1 transcription and nuclear export by Tat and Rev influences viral RNA methylation profiles. Because the production of Tat and Rev requires export and translation of early viral mRNAs, their availability may have been limited at 16 hpi. As Tat accumulates, it promotes the release of paused RNA polymerase II into productive elongation at the HIV-1 promoter(56). In cellular mRNAs, slower elongation is associated with greater m⁶A deposition on nascent transcripts(60, 61), raising the possibility that differences in the transcriptional dynamics of early and late viral RNAs contribute to their distinct methylation profiles. In parallel, the accumulation of Rev promotes the nuclear export of US and PS transcripts through the CRM1-dependent pathway(62), potentially altering their nuclear residence time and exposure to the cellular m⁶A machinery. The distinct nuclear export requirements of viral RNA classes could therefore contribute to the heterogeneous temporal changes in m⁶A modification frequencies observed here. However, whether Tat- and Rev-dependent regulation of viral gene expression influences the deposition or removal of m⁶A at individual sites remains to be established. A second hypothesis is that, because viral transcription had been ongoing for longer by 24 hpi, a greater fraction of viral RNAs had experienced prolonged cytoplasmic exposure to demethylases, allowing progressive removal of internal m⁶A and thereby lowering the methylated fraction relative to 16 hpi. FTO can remove internal m⁶A from cytoplasmic mRNA(63) and has also been shown to interact with Gag to demethylate the unspliced RNA in the nucleus(29), providing a possible enzymatic mechanism. The isoform-specific nature of the observed changes further raises the possibility that differences in RNA secondary structure, protein association or subcellular localization influence the accessibility of individual m⁶A sites to the methylation and demethylation machinery. Further investigation will be required to determine the relative contributions of co-transcriptional m⁶A deposition, post-transcriptional demethylation and RNA turnover to the observed isoform-specific methylation dynamics.

The temporal remodeling of HIV-1 transcripts was not restricted to internal nucleotide modifications but also extended to the 3′ polyA tail. Between 16 and 24 hpi, polyA tail shortening was particularly pronounced for US and PS RNAs, whereas FS mRNAs exhibited comparatively modest changes. Accordingly, the largest shifts were observed in transcripts retaining the D4–A7 or D1–A7 introns, which are characteristic of US and PS RNAs and encompass the Rev response element(64), suggesting a potential link between polyA tail shortening and Rev-dependent nuclear export. Given the expected limited availability of Rev at 16 hpi, its subsequent accumulation may increase the proportion of US and PS RNAs undergoing cytoplasmic translation and associated deadenylation. This hypothesis is supported by previous studies linking polyA tail shortening to translation and ribosome engagement in cellular mRNAs(65–67). In contrast, FS RNAs are exported through the Rev-independent NXF1–NXT1 pathway and may therefore undergo translation-associated deadenylation earlier during infection, potentially explaining the smaller temporal changes in their polyA tail lengths(62, 64, 68). Although consistent with this model, our data do not establish a direct relationship between polyA tail shortening and translational activity, and other factors, including RNA turnover and initial polyadenylation, may also contribute to the observed differences.

Interestingly, virion-associated US RNAs had shorter polyA tails than cytoplasmic US RNAs. This observation raises the question of whether polyA tail length is associated with the partitioning of US RNAs between their two functions as mRNAs and genomic RNAs. One possibility is that polyA tail length contributes to genome selection, with shorter-tailed US RNAs preferentially packaged. Alternatively, shorter tails may reflect the prior cytoplasmic history of packaged RNAs, including potential translation-associated deadenylation, since some US RNAs may first serve as templates for Gag synthesis and subsequently be incorporated into virions(69, 70). The functional partitioning of HIV-1 US RNAs between translation and genome packaging has been linked to transcription start site heterogeneity and alternative 5′ UTR conformations(41, 71, 72). Our findings raise the question of whether 3′ polyA tail length also contributes to this functional partitioning or merely reflects the metabolic history of these RNAs.

In conclusion, our targeted RNA capture approach expands the scope of nanopore dRNA-seq for investigating the HIV-1 transcriptome and epitranscriptome, particularly in contexts where viral RNA abundance is limiting. Beyond resolving the diversity of viral transcript isoforms, this approach reveals changes in chimeric transcription, m⁶A methylation and polyA tail length during the transition to productive infection. Together, our findings highlight the dynamic nature of HIV-1 RNA populations and provide a robust approach for investigating how viral transcription, RNA processing and post-transcriptional regulation contribute to the distinct functional fates of viral RNAs.

## Materials and methods

### Cell culture

SUP-T1 and HEK293T cells were cultivated at 37 °C in 5% CO_2_ respectively in RPMI 1640 (Gibco) and High glucose GlutaMax DMEM (Gibco) media, both supplemented with 10% Fetal Bovin Serum (Life technologies).

### Viral stock production

All infection and transfection experiments were based on the *env*-deficient HIV-1 molecular clone pDRNL4-3ΔEnv for biosafety level 2 containment. Mutants A180C and C179G were generated by site-directed mutagenesis of pDRNL4-3ΔEnv and verified by sequencing. Nucleotide numbering is based on a HIV-1 transcript beginning with two G residues.

Stocks of VSV-G–pseudotyped HIV-1 viruses were produced by transfecting 16 × 10⁶ HEK293T cells in 20 mL DMEM-10% FBS with 10 µg of pDRNL4-3ΔEnv and 2 µg of pCMV-VSV-G expression vectors using polyethylenimine (PEI; Polysciences) at a 1:12 DNA:PEI ratio mixed in 500 uL Opti-Mem (Gibco). Virus-containing supernatants were harvested 48 h post-transfection, clarified by filtration, and purified by ultracentrifugation through a 20% sucrose cushion. Viral pellet was gently resuspended in 300 uL RPMI buffer, pH 7.5, aliquoted in 6X 50 uL and stored in -80 ℃

### Infection, plasmid transfection, and virion RNA isolation

For viral infections, 6 × 10⁶ SUP-T1 cells in 10 mL RPMI-10% FBS were spinoculated with VSV-G-pseudotyped HIV-1 at a multiplicity of infection (MOI) of 1 for 2 h at 500 x *g* and 37 °C, then incubated at 37 °C for 16 h or 24 hpi. For plasmid transfection, 10 × 10⁶ HEK293T cells seeded in 10 mL DMEM-10% FBS were transfected with 4 µg of pDRNL4-3ΔEnv plasmid using PEI at a 1:12 ratio mixed in 500 uL Opti-Mem, and harvested 36 h post-transfection.

At harvest time, infected or transfected cells were washed with 5 mL PBS pH 7.4 (Gibco) and resuspended in 250 µL of 1× Lysis buffer (20 mM HEPES-NaOH pH 7.5, 100 mM KCl, 5 mM MgCl₂, 1 mM DTT, 500 U/mL RNasin (Promega), 1× EDTA-free protease inhibitor cocktail (Pierce), and 0.5% Triton X-100). Cells were mechanically disrupted by passing the suspension 20 times through a 26-gauge needle, and lysates were clarified by centrifugation at 10,000 x *g* for 10 min at 4 °C to recover the soluble supernatant. To isolate genomic RNA from virions, culture supernatants were clarified and pelleted by ultracentrifugation through a 20% sucrose cushion, and viral pellets were directly lysed in 500 µL TRIzol (Invitrogen).

### *In vitro* transcription (IVT) of unmodified HIV-1 RNA

To generate an unmodified viral RNA control, the HIV-1 pDRNL4-3ΔEnv genome sequence was amplified by PCR as two overlapping halves incorporating a 5′ T7 promoter. Each half was transcribed *in vitro* separately using the T7 RNA polymerase, treated with TURBO DNase (Invitrogen) to remove template DNA and purified on column (NucleoSpin Gel and PCR Clean-up with the NTC binding buffer, Macherey-Nagel). The RNAs were then polyadenylated using the E. coli Poly(A) Polymerase (NEB), purified on column, and pooled in equimolar amounts prior to dRNA sequencing library preparation.

### Targeted 5′UTR antisense oligonucleotide capture

To capture HIV-1 transcriptome from cellular lysates, five 3′-biotinylated DNA oligonucleotides spanning the HIV-1 5′UTR (**Table 1**) were ordered from IDT and combined into an equimolar 5-Oligos stock at 5 pmol/µL (1 pmol/µL each). For 2-Oligos capture comparisons, oligonucleotides 3 (HIV_pullbiot_105-134) and 4 (HIV_pullbiot_190-219) were mixed at 5 pmol/µL (2.5 pmol/µL each).

A 50 µL aliquot of lysate was reserved as an unenriched input control, while the remaining 200 µL was mixed with 50 pmol of the biotinylated oligonucleotide pool (2-Oligos or 5-Oligos) and 1 volume of 2× Formamide hybridization buffer (final 1× composition: 25 mM Tris-HCl pH 7.5, 375 mM NaCl, 3 mM EDTA, 1 mM DTT, 50 U/mL RNasin, 0.5% SDS, and 7.5% formamide). Mixtures were denatured for 3 min at 90 °C and hybridized for 1 h at 50 °C with gentle agitation.

For each capture, 200 µL of Dynabeads MyOne Streptavidin C1 (Invitrogen) were washed twice with 1 mL of 1× Formamide buffer, combined with the hybridized lysate–probe mixture, and incubated for 30 min at 50 °C with gentle shaking. Beads were washed twice with 1 mL of 1× Formamide buffer and resuspended in 500 µL TRIzol for RNA extraction.

### RNA extraction and DNase treatment

Total RNA from input lysates, from captured beads, and from pelleted virions was extracted using TRIzol according to the manufacturer’s protocol (Invitrogen) with some optimizations for low RNA amount recovery such as (i) the addition of 1 µl of glycoblue (ThermoFisher Scientific) and isopropanol precipitation for 30 min at -80 °C, (ii) pelletting of the extracted RNA for 30 min at 17.000 x g, 4 °C and (iii) two washes with 75% ethanol to remove all phenol traces. Air-dried RNA pellet was eluted in 12 µL of nuclease-free water. Input RNA samples were treated with TURBO DNase (Invitrogen) following the manufacturer’s instructions and purified on column (NucleoSpin Gel and PCR Clean-up with the NTC binding buffer, Macherey-Nagel). RNA concentration and purity were assessed on a NanoDrop 1000 spectrophotometer (Thermo Fisher Scientific).

### Relative quantification of HIV-1 transcripts by RT-qPCR

Reverse transcription was performed by denaturing 2 µL of purified RNA mixed with 3.85 µM random hexamers and 0.77 mM dNTPs in 13 µL final volume, denatured for 5 min at 65 °C, and immediately chilled on ice. First-strand cDNA synthesis was carried out using SuperScript IV Reverse Transcriptase (Invitrogen) according to the manufacturer’s protocol (20 µL final volume, incubation 5 min at room temperature followed by 1 h at 52 °C). Resulting cDNAs were diluted 1:8 in nuclease-free water and stored at −20 °C. Quantitative PCR reactions contained 5 µL of 1:8 diluted cDNA, PowerUp SYBR Green Master Mix (Applied Biosystems), and 0.5 µM forward and reverse primers (**Table 2)** in 15 µL final. Cycling conditions consisted of 2 min at 50 °C and 2 min at 95 °C, followed by 40 cycles of 15 s at 95 °C, 20 s at 55 °C, and 30 s at 72 °C. Relative enrichment (ΔΔCt) of unspliced (US), partially spliced (PS), and fully spliced (FS) viral transcripts was normalized against 18S rRNA and calculated relative to paired unenriched input RNA.

**Table 2.**
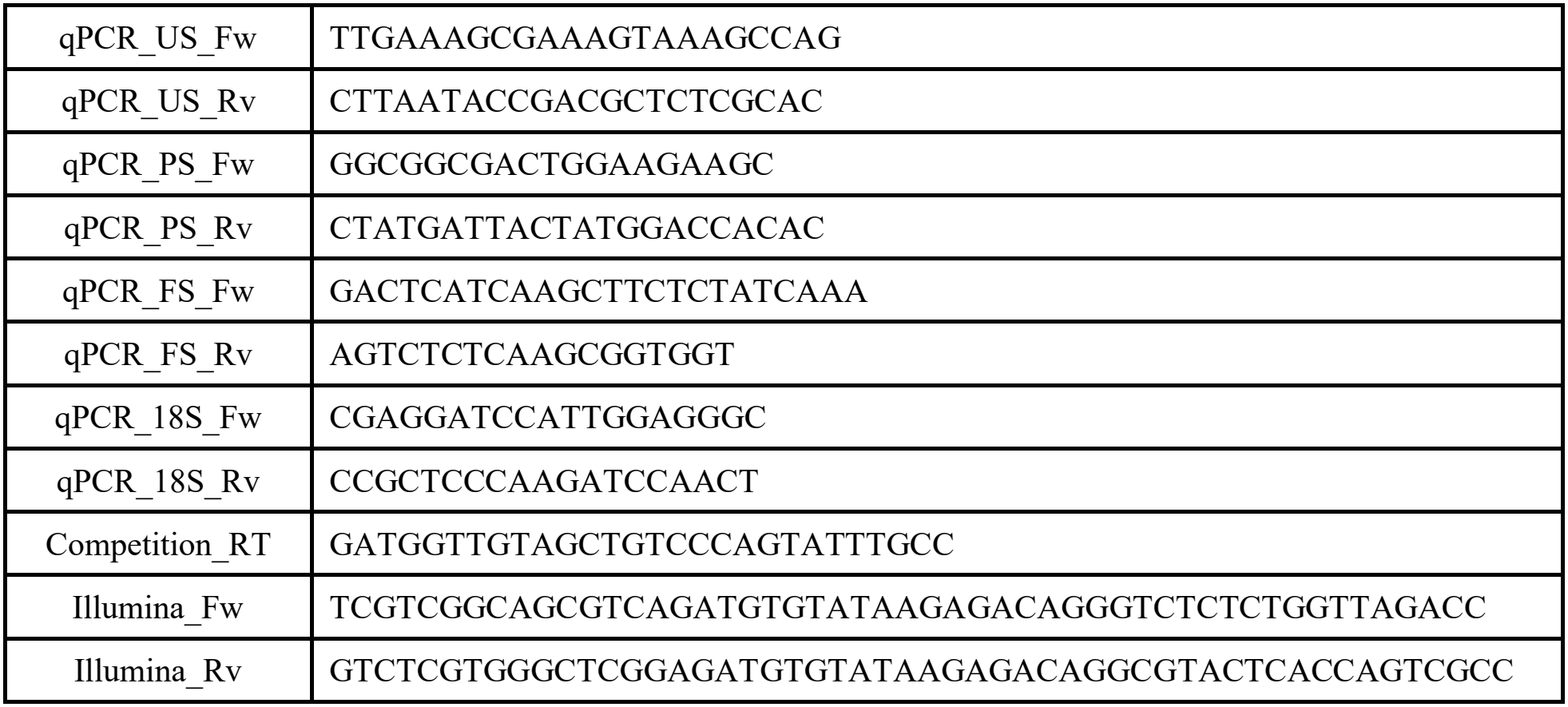
Primer sequences used for RT-qPCR assays and competition assay.

### Competition assay

Competition assays were performed as previously described(41). Briefly, 2×106 HEK293T cells in 2 mL DMEM-10% FBS were transfected with equal amounts of WT and mutant plasmids (600 ng total DNA per well: 300 ng each for two-way mixtures, or 200 ng each for three-way mixtures) using polyethylenimine at a 1:12 DNA:PEI ratio mixed in 100 uL Opti-Mem. Cells and virus-containing supernatants were harvested 24 h post-transfection and lysed directly in 1 ml of TRI-Reagent (Invitrogen) according to the manufacturer’s protocol. Air-dried RNA pellet was eluted in 20 µL of nuclease-free water and treated with TURBO DNase (Invitrogen) following the manufacturer’s instructions and purified on column (NucleoSpin Gel and PCR Clean-up with the NTC binding buffer, Macherey-Nagel). Reverse transcription was carried out as previously described with 0.4 µM of gene specific primer (Competition_RT primer, **Table 2**). Resulting cDNAs were diluted 1:10 in nuclease-free water and stored at −20 °C. The 5’ target region (Position 1-365) was amplified in 50 µl reactions containing 0.25 µM forward and reverse primers carrying Illumina adapter overhangs (**Table 2**), 200 µM dNTPs, 1× Q5 reaction buffer, and 0.02 U/µl Q5 High-Fidelity DNA Polymerase (NEB). Cycling conditions consisted of 1 min at 98 °C, followed by 32 cycles of 10 s at 98 °C, 20 s at 55 °C, and 30 s at 72 °C, with a final extension of 5 min at 72 °C. Amplicons were purified on column (NucleoSpin Gel and PCR Clean-up, Macherey-Nagel; elution in 15 µl NE buffer). Dual-indexing PCR was performed on 40 ng of purified amplicon using 2.5 µl of Nextera DNA CD Indexes (Illumina), 200 µM dNTPs, 1× Q5 reaction buffer, and 0.02 U/µl Q5 polymerase in 14 µl final (2 min at 98 °C, followed by 5 cycles of 30 s at 98 °C, 30 s at 62 °C, and 1 min at 72 °C, with a final extension of 5 min at 72 °C). Indexed libraries were checked on 1.5% agarose gels, pooled, purified on column (eluted in 20 µl NE buffer), and paired-end PE150 sequencing was carried out on an Illumina Novaseq instrument (Novogene).

### Direct RNA sequencing on the Oxford Nanopore PromethION platform

Direct RNA sequencing libraries were prepared from 10 µL of captured RNA or 1 µg of input RNA using the ONT Direct RNA Sequencing Kit (SQK-RNA004), incorporating custom barcoding and HIV-1-specific reverse transcription as explained below.

#### Barcoding and pooling

Samples were barcoded as described in van der Toorn *et al.* (2025)(35). Briefly, 10 µL of RNA was incubated with 2 µL of barcoded adapter and 8 µL of ligation mix containing 1X NEB Quick Ligation buffer, 10 U T4 DNA ligase (*Thermo Scientific)* and 20 U RNasin (Promega) in a 20 µL reaction for 30 min at room temperature, and terminated with 4 µL of 0.5 M EDTA. Captured samples and input samples were pooled separately prior to reverse transcription. Pooled libraries were purified using 1.5 X volumes of SPRI beads (Mag-Bind TotalPure NGS, Omega) with a 10 min incubation on a HulaMixer followed by two washes with 190 µL freshly prepared 80% ethanol. Bead pellets were quickly airdried and RNA was eluted in 26.64 µL of nuclease-free water.

#### HIV-1–specific reverse transcription

Targeted reverse transcription was performed as described by Baek *et al.* (2024)(31). Eluted RNA (26.64 µL) was annealed to 0.86 µL of an equimolar pool of 110 HIV-1-specific DNA oligonucleotides (465.3 µM total) for 5 min at 65 °C, then combined with 8 µL of 5× Induro RT buffer, 2 µL of 10 mM dNTPs, 0.5 µL of RNasin, and 2 µL of Induro Reverse Transcriptase (NEB) in a 40 µL total volume. Reactions were incubated for 2 min at room temperature, 30 min at 60 °C, and 10 min at 70 °C. Captured and input libraries were pooled and purified with 1.5× SPRI beads as above, and eluted in 16 µL of nuclease-free water.

Adapter ligation and sequencing. Eluted RNA-cDNA hybrids (16 µL) were ligated to 5 µL of RNA Ligation Adapter (RLA, ONT) using 3 µL of T4 DNA ligase in 1× NEB Quick Ligation buffer in 30 µL final volume for 30 min at room temperature. The final library was purified with 0.6× SPRI beads, washed twice with 100 µL of Wash Buffer (WSB, ONT), and eluted in 33 µL of RNA Elution Buffer (REB, ONT) for 10 min at room temperature. Library yields were quantified on a Qubit 4 fluorometer (Invitrogen) using Qubit dsDNA HS Assay Kit. Between 60 and 200 ng of final library was prepared and loaded on RNA PromethION flow cell (FLO-PRO004RA, ONT) according to the manufacturer’s instructions. Briefly, RNA PromethION flow cells were primed by two subsequent loading of 500 µL priming mix (975 µL FCF with 25 µL RFT). 32 µL of library mixed with 68 µL of Library Solution (LIS, ONT) and 100 µL of Sequencing Buffer (SB, ONT) were loaded on the primed RNA PromethION flow cell and sequencing was performed for 4–20 h on PromethION™ 2 Solo using MinKNOW v.26.01.15.

### Basecalling, alignment, and isoform quantification

Across independent biological replicates, sequencing libraries comprised 24 hpi unenriched Input (*n* = 4), 24 hpi 2-Oligos capture (*n* = 2), 24 hpi 5-Oligos capture (*n* = 7), 16 hpi unenriched Input (*n* = 1), 16 hpi 5-Oligos capture (*n* = 3), 36 h post-transfection Input (*n* = 2) and 36 h post-transfection 5-Oligos capture (*n* = 2). Raw pod5 signals were basecalled with Dorado (v.2.1.0+48ab35d) using the rna004_sup@v6.0.0 super-accuracy model with polyA tail estimation enabled and demultiplexed using warpdemux (WDX10_rna004_v1_0)(35). To assess overall library composition, demultiplexed reads were aligned against a combined reference index containing the HIV-1 NL4-3 ΔEnv sequence (HIV_NL43deltaEnv) and the human primary genome assembly (GRCh38) using Minimap2 (-x splice), partitioning total sequenced reads into viral, host mRNA, and unmapped/low-quality fractions. For viral transcript analysis, demultiplexed reads were aligned directly to HIV_NL43deltaEnv using Dorado’s alignment module with spliced-alignment presets (--mm2-opts "-x splice"), and alignments were converted to coordinate-sorted, indexed BAM files with SAMtools (v.1.6), discarding unmapped reads.

Read-to-isoform assignment and transcript-level quantification were performed using IsoQuant(73) (v.3.7) with --data_type nanopore guided by the HIV_NL43deltaEnv reference sequence and isoform annotation, retaining uniquely assigned viral reads (assignment_type == "unique") and excluding the ONT RNA calibration strand (RCS_full). Isoforms were classified into unspliced (9 kb), partially spliced (4 kb), and fully spliced (1.8 kb) categories based on exon-intron structure, and full-length viral reads were defined as primary alignments spanning continuously from the 5′ leader region to the canonical 3′ polyadenylation cleavage site. Compositional fidelity between capture and input libraries was evaluated using Pearson (*r*) and Spearman (*ρ*) correlations and two-tailed Student’s *t*-tests with Benjamini–Hochberg false discovery rate (FDR) correction (FDR < 0.05).

### Subsampling rarefaction and discovery power modeling

To compare isoform discovery sensitivity across sequencing depths, total sequenced reads from 24 hpi Input, 2-Oligos, and 5-Oligos libraries were randomly subsampled without replacement across logarithmically spaced depths (200 to 500,000 reads; 100 bootstrap iterations per depth), recording the number of HIV-1 isoforms supported by ≥1 uniquely assigned read. Theoretical isoform discovery for unenriched Input at higher sequencing depths (up to 2 × 10⁷ reads) was modeled analytically via Poisson rarefaction, 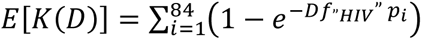 where *f*_HIV_ is the empirical HIV-1 read fraction and *p*_i_ is the relative abundance of isoform i across the 84-isoform viral repertoire.

### Plasmid read-through and premature 5′ polyadenylation analysis

To evaluate transcriptional termination artifacts in plasmid-transfected versus infected cells, reads were aligned to the full proviral plasmid reference (bp 1–10,950). Reads extending past the canonical 3′ LTR polyadenylation cleavage site (nt 7,901) into the downstream plasmid backbone (encompassing cryptic splice acceptors at nt 9,670 and 10,450 and the vector polyA signal at nt 10,818) were classified as 3′ LTR read-through transcripts, whereas reads terminating immediately downstream of the 5′ leader AAUAAA hexamer (nt 73–78) and CA cleavage dinucleotide (nt 96– 97) were quantified as premature 5′ R-region polyadenylated transcripts (Short-R polyA).

### Host-HIV-1 chimeric transcript and proviral integration site analysis

To identify chimeric host-viral transcripts and infer proviral integration loci, primary HIV-1 alignments (samtools view -F 2308) from infection libraries were parsed using pysam (v.0.23.3) to extract reads containing supplementary alignments (SA tags) or non-polyA 5′ or 3′ soft-clipped overhangs ≥ 30 nt (excluding overhangs with >75% A or T content). Extracted overhang sequences were aligned to the human primary reference genome assembly (Homo_sapiens.GRCh38.dna.primary.fa) using Minimap2 (-x map-ont), retaining high-confidence genomic alignments with mapping quality MAPQ ≥ 20 and aligned length ≥ 25 nt. Chimeric reads were categorized by junction architecture (3′ LTR read-through, Host → HIV 5’LTR U3, HIV SD1 → Host, HIV SD4 → Host, and Host → 5′ LTR). Inferred host integration coordinates were clustered within ±100 bp windows (n = 1,516 pooled loci at 24 hpi; n = 135 loci at 16 hpi), annotated against GRCh38 gene coordinates as intragenic or intergenic, and normalized per accessible megabase (Int/Mb) excluding centromeres and acrocentric p-arms.

### Base-level and isoform-resolved m⁶A modification analysis

Per-read m⁶A probabilities stored in the MM/ML SAM tags were summarized using modkit (v.0.6) via modkit modbam summary (--mod-threshold a:0.90) and extracted at single-read resolution using modkit extract calls (--bgzf --ignore-index -q 200). Custom Python scripts running pandas (v.3.0.1) quantified site-specific m⁶A stoichiometry across probability thresholds (0.10, 0.50, 0.80, 0.90, and 0.99; canonical code a) as the ratio of modified calls to total evaluated calls.

To obtain isoform-resolved modification profiles, primary BAM alignments were partitioned into unspliced, partially spliced, and fully spliced subsets using pysam (v.0.23.3) based on IsoQuant read assignments, sorted and indexed with SAMtools (v.1.6), and aggregated using modkit pileup (--filter-threshold 0.80), requiring valid_coverage ≥ 25. To eliminate basecalling artifacts and splice-junction mapping noise, candidate m⁶A sites were filtered through a multi-step pipeline: (i) minimum coverage of ≥ 25 reads (capture) or ≥ 20 reads (input) with ≥ 5.0% modification frequency; (ii) presence of a canonical DRACH consensus motif (D = A/G/U, R = A/G, H = A/C/U) within a ±1 nt window of the modified adenine (except for validated benchmark sites); and (iii) exclusion of sites within ±8 nt of annotated HIV-1 splice junctions (nt 289, 4444, 4459, 4900, 5323, 5522, 5541, 5554, 5590, 5625, 6623, 6647, and 7901) or within homopolymeric runs (≥3 consecutive modified adenines). Adjacent candidate coordinates within ± 2 nt were consolidated into discrete peak loci anchored at the highest-coverage position. Differential m⁶A stoichiometry between conditions (36 h transfection vs. 24 hpi infection; 16 hpi vs. 24 hpi) was evaluated using two-sided Fisher’s exact tests on modified versus unmodified read counts (|Δm⁶A| ≥ 15% or ≥ 10 %, *p* < 0.05).

### PolyA tail length estimation and statistical analysis

Per-read polyA tail lengths were extracted from the pt tag of primary BAM alignments (samtools view -F 2308, pt > 0) using pysam (v.0.23.3) and merged with unique IsoQuant isoform assignments. PolyA tail length distributions were compared globally, across viral splicing classes, across cellular versus virion unspliced genomic RNA, and between intron-retained and spliced-out reads for major HIV-1 splice junctions (n ≥ 50 reads per state; ΔPoly(A) = median_retained − median_spliced out). Isoform-level temporal shifts (24 hpi − 16 hpi) were evaluated for transcripts supported by n ≥ 15 reads at both timepoints using two-sided Mann–Whitney *U* tests with Benjamini–Hochberg FDR correction (|ΔPoly(A)| ≥ 15 nt and *p*_adj < 0.05). Downstream statistical analyses and visualizations were performed in Python using pandas (v.3.0.1), SciPy, Seaborn (v.0.13.2), Matplotlib (v.3.10.8), and Plotly Express (v.6.5.2).

## Acknowledgement

We thank Nathan Sherer and Ryan T. Behrens for helpful discussions regarding the HIV-1 capture strategy.

## Contributor Information

Ulyana Myerkina, Architecture et Réactivitié de l’ARN, Université de Strasbourg, CNRS, Institute of Molecular and Cellular Biology (IBMC), 2 Allée Konrad Roentgen, 67000 Strasbourg, France.

Redmond P Smyth, Architecture et Réactivitié de l’ARN, Université de Strasbourg, CNRS, Institute of Molecular and Cellular Biology (IBMC), 2 Allée Konrad Roentgen, 67000 Strasbourg, France.

Anne-Sophie Gribling-Burrer, Architecture et Réactivitié de l’ARN, Université de Strasbourg, CNRS, Institute of Molecular and Cellular Biology (IBMC), 2 Allée Konrad Roentgen, 67000 Strasbourg, France.

### Authors contributions

ASGB and RPS designed the research. UM and ASGB performed the research. UM, ASGB and RPS analysed the data. ASGB, UM and RPS wrote the paper.

