## supplementary figures for "Targeted direct RNA sequencing reveals transcriptional and post-transcriptional remodeling of HIV-1 RNAs during infection"

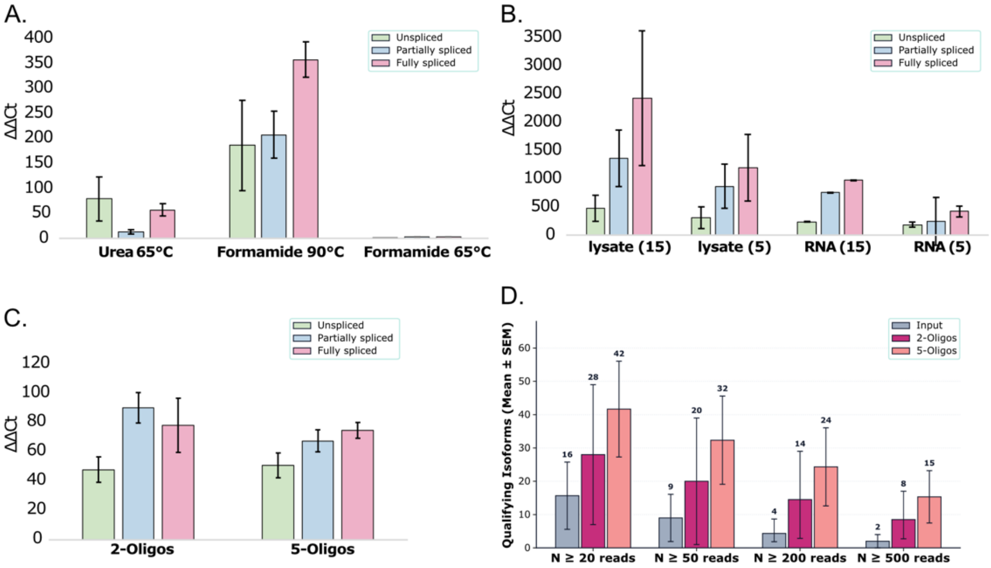


**Fig S1. Optimization of HIV-1 5′UTR capture conditions. a-c.** RT-qPCR enrichment (ΔΔCt; mean ± SD) of unspliced (green), partially spliced (blue), and fully spliced (pink) HIV-1 transcripts across protocol optimization steps: **A.** Denaturing buffer additives and temperatures comparing 4 M urea at 65 °C, 7.5% formamide at 90 °C, and 7.5% formamide at 65 °C. **B.** Probe amount (15 pmol vs. 5 pmol total 5-oligo mix) and starting material (cell lysate vs. purified total RNA). **C.** Capture efficiency using 2-Oligos versus 5-Oligos probe sets. **D.** Number of qualifying HIV-1 isoforms (mean ± SEM; rounded means indicated above bars) meeting minimum read-depth thresholds ($N \geq 20$, $\geq 50$, $\geq 200$, and $\geq 500$ reads) in unenriched Input (grey), 2-Oligos (magenta), and 5-Oligos (coral) dRNA-seq libraries.

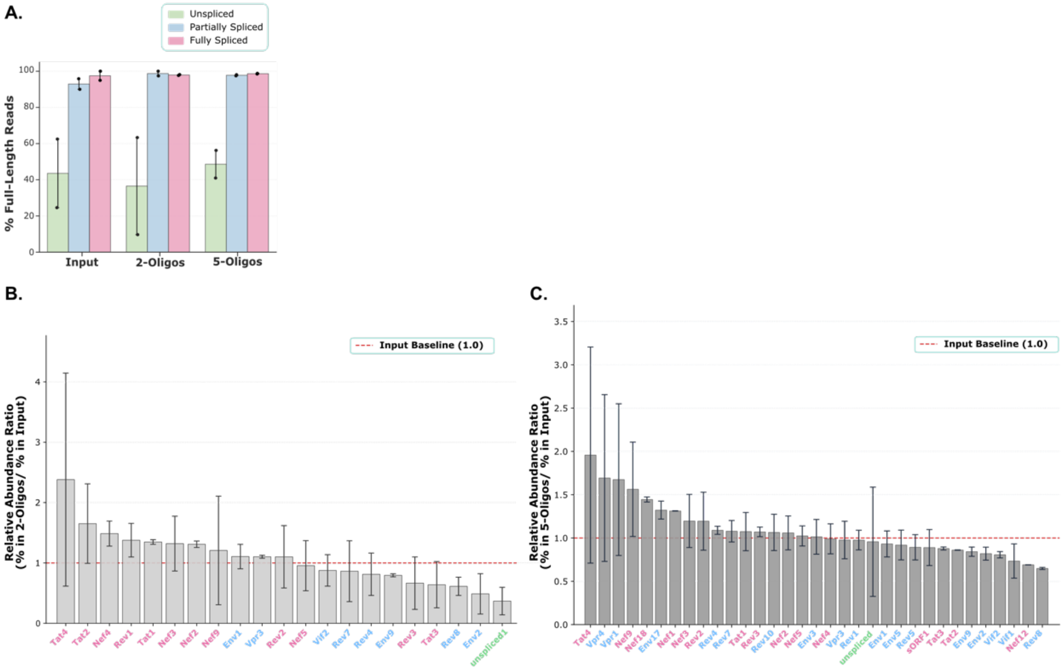


**Fig S2. Read integrity and isoform-level enrichment across 2-Oligos and 5-Oligos capture libraries. A.** Percentage of full-length reads across unspliced (green), partially spliced (blue), and fully spliced (pink) transcripts in Input, 2-Oligos, and 5-Oligos libraries (mean ± SD; individual replicates overlaid). **B, C.** Individual isoform relative abundance ratios (mean ± SD) normalized to paired unenriched Input (red dashed line at 1.0) for 2-Oligos capture (**B**) and 5-Oligos capture (**C**). Isoforms are ordered by decreasing ratio, with x-axis labels colored by splicing class.

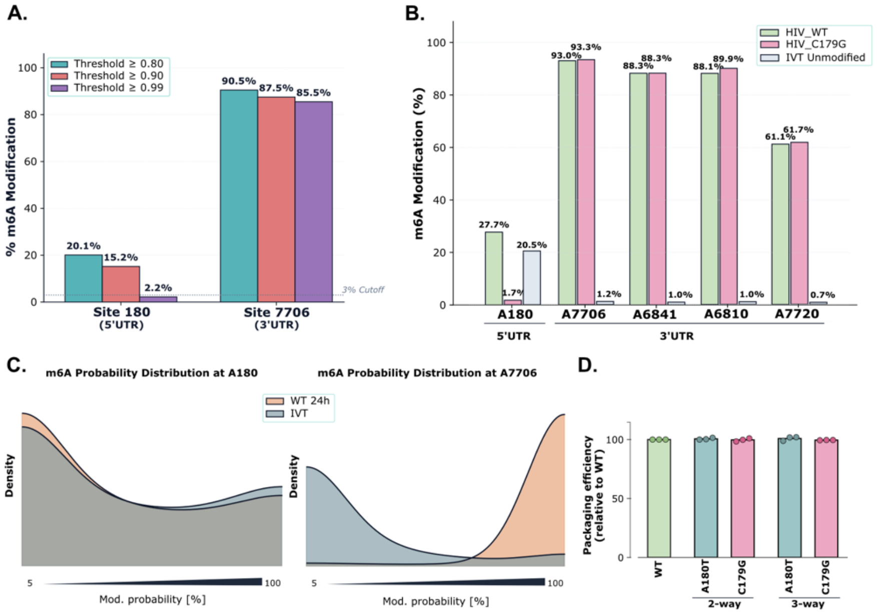


**Fig S3**. **Filtering of false-positive Dorado $m^6A$ basecalling artifacts in the HIV-1 5′UTR. A.** Apparent $m^6A$ modification percentage called by Dorado across probability thresholds (≥ 0.80, teal; ≥ 0.90, red; ≥ 0.99, purple)

relative to the 3% detection cutoff (dotted line) at the 5′UTR position A180 and the 3’UTR canonical DRACH site A7706. **B.** Site-specific $m^6A$ modification frequencies (%) across wild-type HIV-1 (HIV_WT, green), C179G mutant (HIV_C179G, pink), and unmodified *in vitro*-transcribed viral RNA (IVT Unmodified, grey) at A180 versus four bona fide $m^6A$ sites. **C.** Kernel density distributions of per-read Dorado $m^6A$ modification probabilities (5%-100%) comparing wild-type HIV-1 at 24 hpi (WT 24h, peach) and unmodified IVT RNA (IVT, slate grey) at A180 (left) versus A7706 (right). **D**. Competitive packaging efficiency of A180T and C179G mutants relative to WT. Each mutant was co-transfected with WT alone (2-way) or in combination (3-way) in HEK293T cells. Packaging efficiency was defined as the ratio in virion versus in cellular RNA and normalized to WT (100%). Bars show geometric means and dots represent biological replicates (n=3; all $p>0.1$, ns).

**A.**

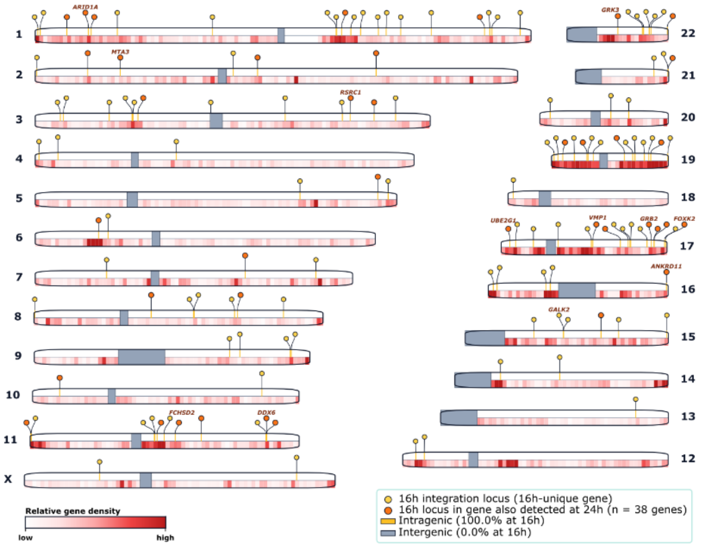


**B.**

| Chr | Loci (n) | Int / Mb* | Gene (%) |
| --- | --- | --- | --- |
| chr1 | 20 | 0.08 | 100.0% |
| chr2 | 6 | 0.03 | 100.0% |
| chr3 | 12 | 0.06 | 100.0% |
| chr4 | 3 | 0.02 | 100.0% |
| chr5 | 3 | 0.02 | 100.0% |
| chr6 | 2 | 0.01 | 100.0% |
| chr7 | 3 | 0.02 | 100.0% |
| chr8 | 7 | 0.05 | 100.0% |
| chr9 | 4 | 0.03 | 100.0% |
| chr10 | 2 | 0.02 | 100.0% |
| chr11 | 11 | 0.08 | 100.0% |
| chrX | 2 | 0.01 | 100.0% |
| chr12 | 2 | 0.02 | 100.0% |
| chr13 | 1 | 0.01 | 100.0% |
| chr14 | 2 | 0.02 | 100.0% |
| chr15 | 6 | 0.07 | 100.0% |
| chr16 | 5 | 0.07 | 100.0% |
| chr17 | 16 | **0.20** | 100.0% |
| chr18 | 1 | 0.01 | 100.0% |
| chr19 | 14 | **0.26** | 100.0% |
| chr20 | 3 | 0.05 | 100.0% |
| chr21 | 3 | 0.09 | 100.0% |
| chr22 | 7 | **0.20** | 100.0% |
| **Total** | **135** | **0.05** | **100.0%** |

*Integrations per accessible Mb (excluding centromeres & acrocentric p-arms).

**Fig S4.** Genome-wide distribution of HIV-1 proviral integration sites at 16 hpi. A. Karyogram of human chromosomes 1-22 and X showing HIV-1 integration loci at 16 hpi ($n = 135$). Yellow circles mark integration sites uniquely found in the 16 hpi condition and red circles the integration sites shared in both 16 hpi and 24 hpi conditions ($n = 38$ shared genes, orange; representative genes labeled). Internal ticks indicate intragenic (yellow) versus intergenic (grey) insertions, grey blocks denote centromeres and acrocentric p-arms, and chromosomal heatmaps indicate gene density. B. Chromosome-by-chromosome summary of 16 hpi integration loci (Loci (n)), integration density per accessible megabase excluding centromeres and acrocentric p-arms (Int / Mb), and percentage of intragenic integrations (Gene (%)).

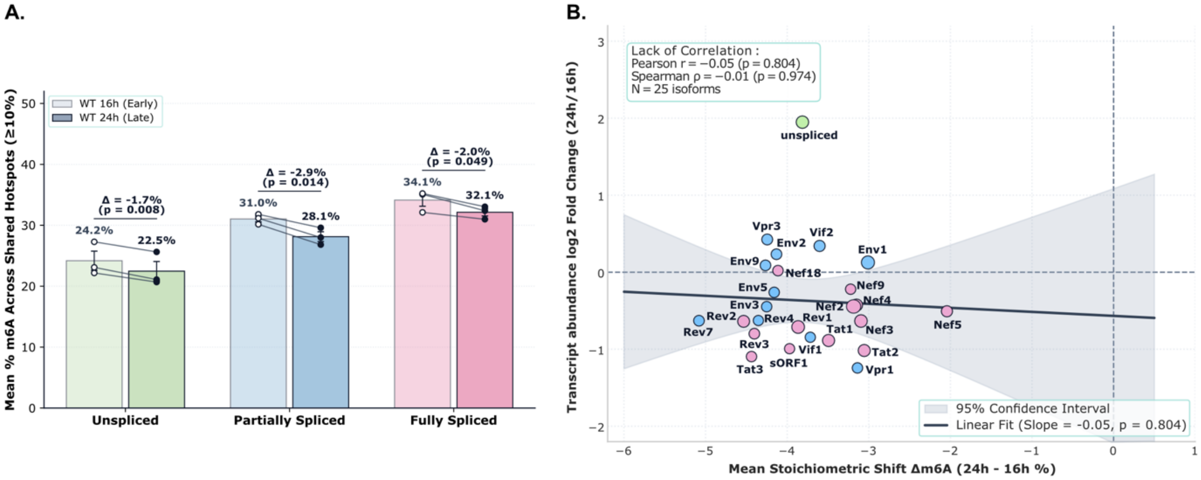


**Fig S5. Global $m^6A$ hotspot dynamics and independence from transcript abundance changes between 16 h and 24 h post-infection. A.** Mean $m^6A$ modification percentage across shared viral hotspot sites (≥10% stoichiometry) in unspliced (green), partially spliced (blue), and fully spliced (pink) transcripts at 16 hpi (lighter bars) versus 24 hpi (darker bars), with paired biological replicates linked by solid lines and paired *t*-test *p*-values annotated above each group. **B.** Correlation between mean isoform-level $m^6A$ stoichiometric shift ($\Delta m^6A$, 24 h − 16 h %) and transcript abundance $\log_2$ fold change (24 h / 16 h) across $N = 25$ isoforms, colored by splicing class, with linear regression fit and 95% confidence interval.
